# CRISPRi-TEST: A Platform for Systematic Evaluation of sgRNA Efficacy and Off-Target Repression for CRISPRi

**DOI:** 10.64898/2026.12.07.771941

**Authors:** James R. Xue, Neta Nnabuenyi, Jonathan S. Weissman, Gene-Wei Li

**Affiliations:** Department of Biology, Massachusetts Institute of Technology, Cambridge, MA, USA; Howard Hughes Medical Institute, Massachusetts Institute of Technology, Cambridge, MA, USA; Whitehead Institute for Biomedical Research, Cambridge, MA; The University of Southern Mississippi, Hattiesburg, MS, USA; David H. Koch Center for Integrative Cancer Research, Massachusetts Institute of Technology

## Abstract

Gene silencing via CRISPR interference (CRISPRi) is widely used to interrogate gene function, yet it remains challenging to select sgRNAs accounting for both guide efficacy and genome-wide off-target effects. Here, we introduce CRISPRi-TEST (CRISPRi Target Efficacy and Specificity Testing), a high-throughput pooled platform for systematically quantifying both on-target RNA knockdown and off-target repression across ∼10^4^ sgRNAs. By embedding test sites into reporter RNAs that contain sgRNA-specific barcodes, we measured the effect of a given sgRNA across its intended target site and all possible PAM-adjacent 8-nt seed-matched sites across the genome (∼10^5^ combinations). The resultant data for *Bacillus subtilis* revealed principles governing high on-target efficacy, demonstrated that predicting off-target activity requires broader locus context, and established a panel of effective sgRNAs with minimized off-target effects. CRISPRi-TEST offers a generalizable route to effective sgRNA selection. The compact, validated libraries it produces enable large combinatorial screens and screens limited by low transformation efficiency or cell number.

## Introduction

The field of functional genomics has been revolutionized by high-throughput targeted perturbation screens using the CRISPR-Cas9 system^1,2^. In this technology, custom 20-nt regions of single-guide RNAs (sgRNAs) direct a Cas9 nuclease to specific complementary loci across the genome^3^. A widely used derivative is CRISPR interference (CRISPRi), which employs a catalytically inactive Cas9 (dCas9) to repress transcription without cleaving DNA^4,5^. By expressing many sgRNAs alongside dCas9, gene functions can be systematically interrogated on a massive scale^6–8^. However, designing effective sgRNAs remains challenging due to variable targeting efficiency, off-target transcript repression, and fitness constraints that limit screen applicability^9–12^.

The efficacy of sgRNA at intended target sites can be variable. Evaluating individual sgRNAs via qPCR or RNA-sequencing directly measures gene repression but cannot scale to thousands of targets. Pooled single-cell approaches such as Perturb-seq can directly quantify on-target repression for many sgRNAs in parallel^13,14^, but they require transcriptome-wide sequencing of every cell and remain costly for routine guide validation. Conversely, pooled sgRNA fitness screens can evaluate knockdown efficiency by targeting essential genes and measuring fitness defects^6,8,15,16^; however, this approach is not amenable to sgRNAs targeting non-essential genes. Moreover, while fitness screens can establish general sgRNA design principles^9,11,17,18^, they measure downstream physiological consequences rather than direct transcriptional repression. Relying solely on downstream fitness can miss effective sgRNAs because intracellular feedback can buffer RNA knockdown before phenotypes manifest, and pronounced RNA depletion may not always produce detectable growth defects.

Furthermore, standard CRISPRi sgRNA selection approaches make it challenging to minimize genome-wide off-target transcript repression, which occurs when an sgRNA stably binds unintended partial seed-matched regions and causes transcriptional repression of surrounding genes. Previous attempts to assess CRISPRi off-target activity have relied on essential loci screens, where sgRNAs with partial seed-matches to essential regions induce unexpected fitness deficits^18–21^. However, these studies leave off-target effects in non-essential regions systematically uncataloged. Additionally, relying solely on downstream fitness metrics may miss instances where dCas9 binding represses RNA without causing detectable growth defects.

More recently, genome-wide Perturb-seq datasets have been leveraged to nominate off-target binding events directly from transcriptional signatures^22^. Such analyses are retrospective, however, finding off-target liabilities only after a costly genome-scale screen has been run. A dedicated measurement platform of off-target repression across both essential and non-essential regions, obtainable in advance, is still lacking. Such unmeasured off-target interactions can confound experimental interpretation, because observed phenotypes may be driven by unintended off-target repression rather than by target knockdown.

To offset sgRNA efficiency and off-target concerns, CRISPRi screens often include multiple sgRNAs per gene and aggregate their individual effects into a single gene-level score. However, this strategy is poorly suited to applications that require a compact library. Such constraints arise in large-scale disruption screens that pair sgRNA perturbations with high-dimensional readouts, in which thousands of guides are evaluated against thousands of regulatory regions or against transcriptome-wide profiles. They also arise in systems limited by transformation efficiency or by the number of cells that can be profiled such as in single-cell RNA sequencing or rare tissue samples. Even where library size is not limiting, including extra guides per gene adds cloning and sequencing burden without establishing which guides repress their targets. Consequently, an ideal sgRNA selection strategy should satisfy the criteria: (1) target-matched sgRNAs must function effectively and (2) effects on potential off-target sites in the genome must be minimized. Additionally, (3) when non-fitness readouts are prioritized (such as transcriptomic profiling in Perturb-Seq), sgRNAs must avoid severe fitness effects so that downstream phenotypic effects remain measurable. To our knowledge, no existing method addresses all three criteria at once.

Here, we develop CRISPRi-TEST to address all three criteria. We do so by leveraging CRISPRi’s ability to repress transcription when targeting gene bodies in bacteria^10^. Through CRISPRi-TEST, we provide a robust framework for simultaneously evaluating sgRNA performance and fitness effects, establishing a curated resource of high-confidence, low-off-target sgRNAs for *Bacillus subtilis*. In developing CRISPRi-TEST, we uncovered key design principles for sgRNAs, including the critical role of purines at the first nucleotide. Furthermore, we established computational models to predict on-target guide RNA efficacy and demonstrated that off-target prediction requires additional modeling beyond base effects downstream of the target site. Together, these advances position CRISPRi screening for combinatorial perturbation designs and for hosts with low transformation efficiency.

## Results

### CRISPRi-TEST Assay Design and Implementation

In CRISPRi-TEST, every sgRNA/test-site pair is encoded on a unique reporter transcript, allowing the repression effect of each sgRNA on a test site to be measured independently and in parallel by deep sequencing (Figure 1A). The reporter transcript contains an sgRNA-specific barcode adjacent to the test site, enabling readout of the corresponding pairing. This design parallels base and prime editing "sensor" libraries, in which each guide RNA is paired on the same construct with a synthetic copy of its target site^23–25^. Each cell contains one reporter construct, and a single pool of cells can contain tens of thousands of sgRNAs paired to their desired target sites. The RNA level of each test site/barcode combination can be measured by comparing its frequency in the RNA pool relative to the DNA pool using short-read deep sequencing. The target sites can be swapped for exact 20 bp matches to the binding site of sgRNAs or partial seed matches (including off-target sites and sgRNAs targeting genes with fitness effects) to test for candidate off-target sites. An effective target site lets the sgRNA block transcription and lower reporter transcript levels (Figure 1A, left), while an ineffective site leaves transcript levels unchanged (Figure 1A, right). To control for the effect of barcode and test site on reporter transcript levels independently of sgRNA targeting, all target sites are compared with corresponding control targets possessing a mutated PAM site (Figure 1B).

**Figure 1.**
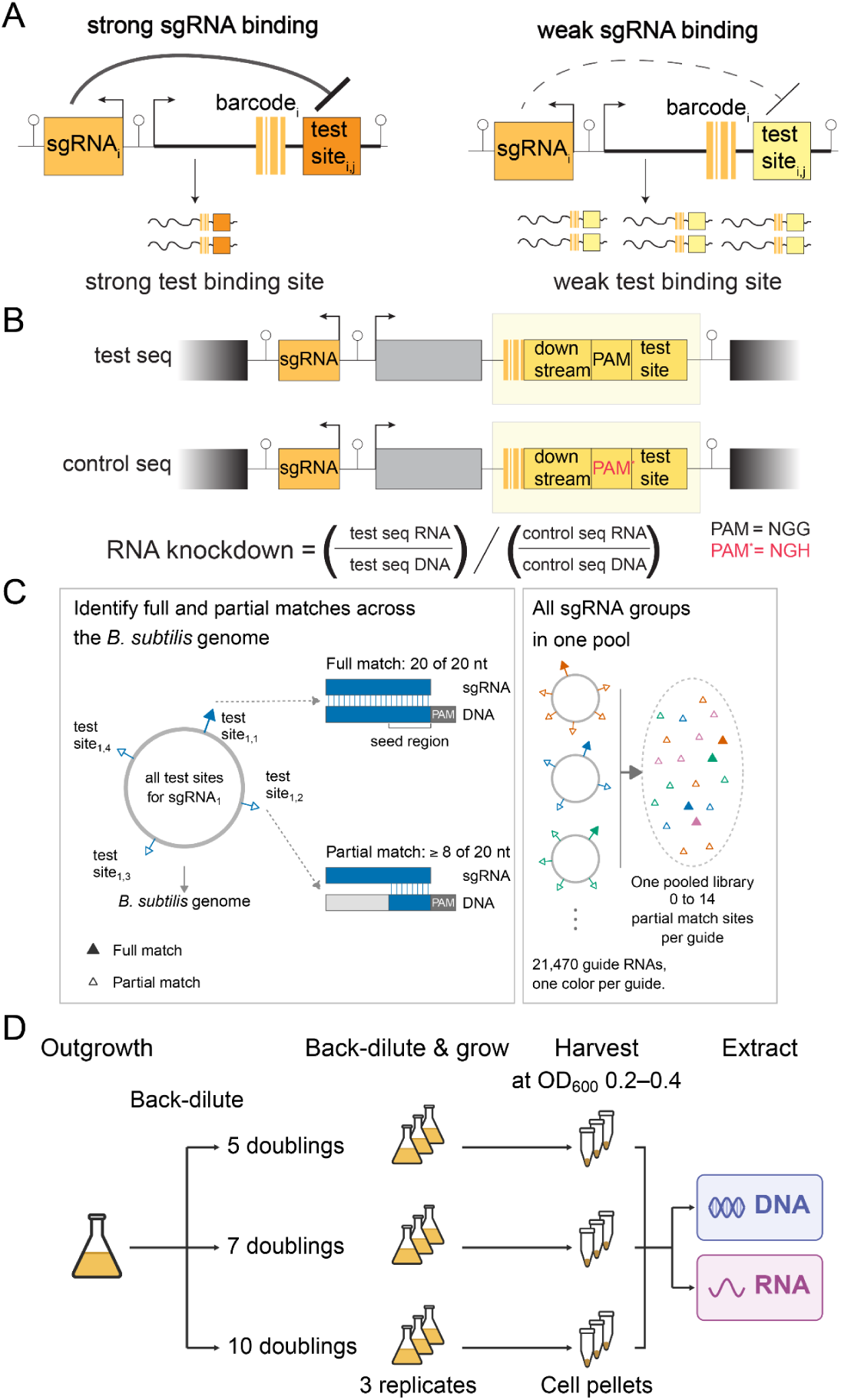
Experimental and computational design of CRISPRi-TEST. (A) Overview of the reporter assay used to quantify sgRNA activity at test sites. Efficient sgRNA binding leads to strong transcriptional repression and reduced reporter RNA levels, whereas weak binding results in uninhibited transcription. (B) Strategy for calculating RNA repression as the ratio of test site RNA/DNA abundance normalized to a single-nucleotide PAM-mutated control, isolating targeting-specific repression from sequence-dependent baseline effects. (C) Schematic of candidate target site generation across the *B. subtilis* genome, including on-target sites (exact 20 bp matches) and putative off-target sites (≥ 8 bp seed matches). (D) Growth and sampling protocol for the pooled library. Transformed *B. subtilis* cells were cultured for specified cell doublings prior to harvesting DNA and RNA for high-throughput sequencing.

The reporter library is built from a synthesized oligo pool, in which each oligo contains a sgRNA, a barcode, and a test site. After cloning the oligo into a plasmid backbone, a reporter gene (i.e. GFP) is inserted between the sgRNA and the test site/barcode region (Figure S1), with a promoter driving the expression of the test site/barcode. The library is integrated into cells for stable expression, after which RNA and DNA are extracted and processed for short-read sequencing. The sgRNA repression effect is scored as the log2-fold change in reporter RNA relative to its DNA abundance (see Methods).

We implemented this assay by designing a comprehensive library of sgRNAs and their target sites covering the *B. subtilis* genome. In our CRISPRi-TEST screen, we designed sgRNAs covering all protein-coding genes (21,002 sgRNAs), pseudogenes (402 sgRNAs), and small RNAs (excluding tRNAs and rRNAs; 165 sgRNAs) in *B. subtilis*. For essential genes, we also included a set of single-nucleotide mismatched guides (4,309 total) to allow for milder knockdowns. These sgRNAs were selected based on existing design criteria to ensure high targeting efficacy for their intended genes while minimizing partial seed matches across the rest of the genome (see **sgRNA initial selection** in Methods). For each designed sgRNA, we identified all 8-nt seed matches across the *B. subtilis* genome and included them as putative off-target test sites (Figure 1C).

After transforming the library into *B. subtilis*, we cultured the cells in biological triplicate and harvested bacteria for DNA and RNA extraction after 5, 7, and 10 generations (Figure 1D). The RNA and DNA were then quantified through deep sequencing, and sgRNA efficacies derived. High correlation of RNA counts across replicates at each timepoint (all R^2^ ≥ 0.90) confirmed the reproducibility of the assay (Figure S2).

### Quantifying Transcript Repression and Cellular Fitness

CRISPRi-TEST accurately captured expected patterns of sgRNA-induced repression. After 5 generations, sgRNAs targeting the GFP reporter gene showed strong repression of reporter RNA overall, whereas test sites bearing PAM mutations had essentially no reduction, confirming screen functionality (Figure 2A, Figure S3A). Aside from positive GFP-targeting controls, test sites perfectly matching the binding sites of expressed sgRNAs were on average the most strongly repressed, followed by sgRNAs with single-nucleotide mismatches to the test site (Figure 2A). Potential off-target regions showed minimal repression as a class (Figure 2A), though repression increased with longer seed match lengths (Figure S4).

**Figure 2.**
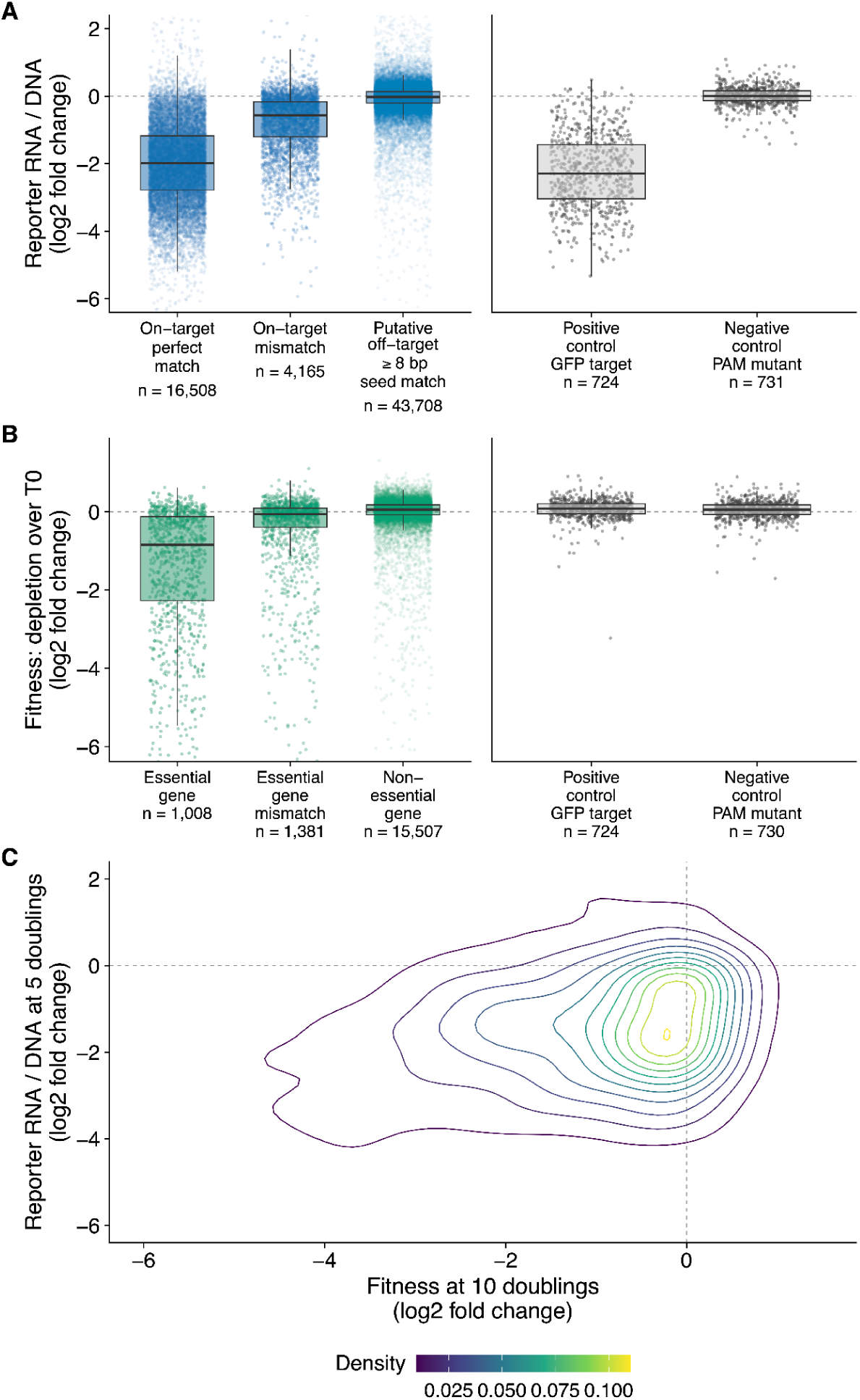
CRISPRi-TEST measurements of transcript-level repression and cellular fitness. (A) Comparison of reporter RNA repression for on-target (perfect match), putative off-target (≥ 8 bp seed match), positive control (GFP-targeting), and negative control (PAM mutant) sgRNAs. (B) Fitness depletion across library target categories. sgRNAs targeting essential genes exhibit pronounced depletion over time, whereas non-essential targets and negative controls show minimal fitness effects. (C) Concordance between transcript repression (5 doublings) and fitness depletion (10 doublings) for essential gene targets (contour density greatest in quadrant 3). For (A) and (B), boxes show the median and interquartile range, whiskers the furthest sgRNA within 1.5 × IQR; outliers are not plotted.

Efficacy also depended strongly on which strand the test site occupied. Consistent with previous reports^4,6,17^, test regions in which the sgRNA binds to the non-template strand of the reporter yielded a substantially higher proportion of effective sgRNAs than those on the template strand (88.8% vs. 26.2% at 5 doublings). Although efficacy was lower for template-strand sites, the notable 26.2% demonstrates that functional sgRNAs can still be identified in these regions, highlighting the assay’s capacity to prioritize template-strand sgRNAs when non-template options are limited.

Additionally, we quantified how often off-target activity arises genome-wide. Overall, 7.2% of all potential off-target sites (i.e., those with PAM-adjacent 8-nt match) exhibited statistically significant effects. In this dataset, the probability of a sgRNA exhibiting a significant off-target effect somewhere in the genome is 15%, indicating that a non-trivial fraction of sgRNAs may induce off-target activity. Because we selected sgRNAs that minimized the number of PAM-adjacent 8-nt seed matches across the genome (see sgRNA initial selection in Methods), this 15% rate represents a lower bound for off-target probability when selecting sgRNAs without considering partial seed matches in the genome.

CRISPRi-TEST also enables measurements of sgRNA fitness effects. Fitness deficits were largest for sgRNAs targeting essential genes perfectly, intermediate for those bearing a single-nucleotide mismatch to an essential-gene target, and smallest for sgRNAs targeting non-essential genes (Figure 2B). Cellular fitness effects from sgRNAs were strongest after 10 generations (Figure S3A). Interestingly, many sgRNAs targeting essential genes showed strong repression but no substantial fitness effect (Figure 2C), possibly because of buffering mechanisms, such as compensatory feedback or baseline expression that exceeds what the cell requires. This reinforces that fitness is not a reliable proxy for sgRNA efficacy.

The observation that RNA repression was strong even at earlier time points aligns with the expectation that transcript levels decrease prior to observable physiological fitness effects at later periods. This follows from the kinetics of the two readouts: repression reaches steady state within a few RNA half-lives, while fitness effects accumulate over successive generations. Interestingly, RNA repression is greater at earlier time points (5 and 7 generations) than at the 10-generation time point (Figure S3B), potentially due to downstream physiological changes. Because repression is greatest before physiological effects become pronounced, RNA sampling during maximal fitness effects may understate knockdown. We therefore recommend that bacterial CRISPRi studies quantify RNA at early time points and assess fitness separately at later time points.

### Sequence Determinants of On- and Off-Target Efficacy

Next, we identified the key sequence features underlying sgRNA efficacy. Subsetting on sgRNAs with statistically significant activity, we observed that having purine nucleotides within the first 9 bases of the sgRNA is strongly correlated with functionality (Figure 3A). We hypothesize that this pattern reflects transcription start site preferences for purines. Indeed, sgRNAs without purines in the first few bases suffer reduced efficacy toward their target (Figure 3B). Features explaining off-target efficacy were less pronounced. However, an increased frequency of guanine residues adjacent to the PAM site correlated with stronger off-target activity (Figure 3C), with a guanine immediately proximal to the N in NGG exerting the strongest influence despite a modest effect size (Figure 3D).

**Figure 3.**
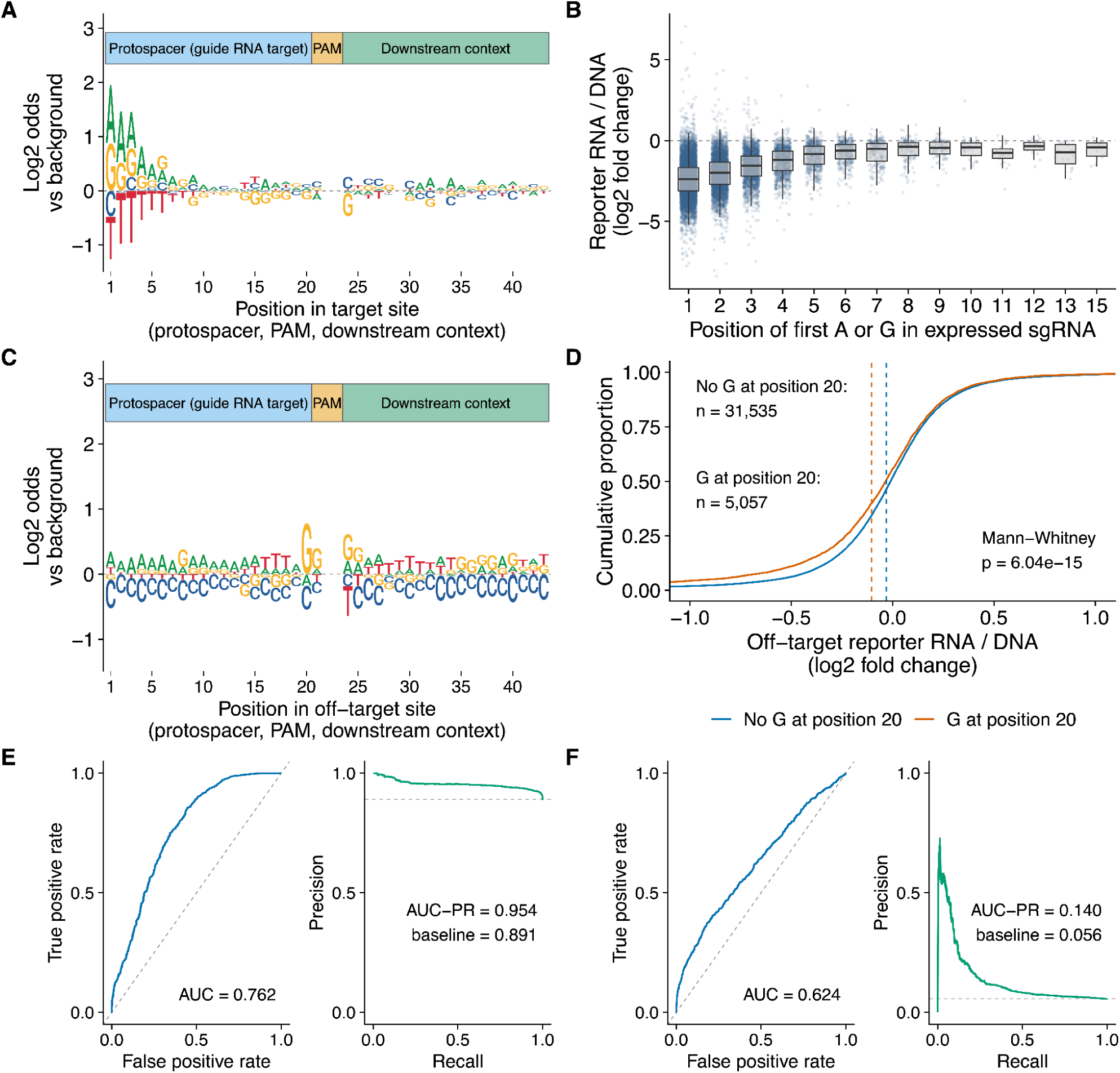
Sequence features and machine learning models predicting sgRNA efficacy. (A) Single-nucleotide feature importance across protospacer, PAM, and downstream regions, demonstrating the strong impact of purine residues in the beginning of the guide RNA on on-target efficiency. (B) Relationship between reporter RNA repression and the position of the first purine in the expressed sgRNA. (C) Nucleotide preferences associated with off-target activity, highlighting an enrichment of guanine residues adjacent to the PAM site. (D) Cumulative distribution function of off-target repression for sites with or without a guanine at position 20. (E) Receiver operating characteristic (ROC) and precision-recall (PR) curves for XGBoost models predicting on-target guide efficacy. (F) ROC and PR performance metrics for predicting off-target repression across partial seed-match sites.

Using our CRISPRi-TEST dataset, we trained computational models to evaluate whether target site efficacy can be predicted computationally. Using 16,508 on-target sgRNA data points (70% training, 30% testing), we constructed 102 features, including protospacer positions 1–20 (80 one-hot base indicators), mononucleotide and dinucleotide composition percentages, the longest poly-A run, and the position of the first purine in the expressed sgRNA. We first applied XGBoost^26^ models, which capture non-linear interactions among features. A model using all features was predictive of on-target efficacy, with an AUC (area under the receiver operating characteristic curve) of 0.762 and an AUC-PR (area under the precision-recall curve) of 0.95 (baseline AUC-PR of 0.89; Methods) (Figure 3E). However, applying the same feature set to predict off-target guide efficacy across 36,592 data points yielded an AUC of 0.65 and an AUC-PR of 0.14 (baseline AUC-PR of 0.054) (Figure 3F), indicating more limited predictability. Off-target guide efficacy was not primarily driven by sgRNA sequence alone, as models trained solely on sgRNA features exhibited lower predictive performance than the full model (Figure S5B). Incorporating 20 bases of downstream sequence context did not substantially improve model performance for either task, suggesting that the poor predictability of off-target effects is not due to a lack of sequence context. Single-variable models using top predictive features (e.g., first purine position for on-target and percent cytosine for off-target) as well as elastic net regression perform less well than XGBoost (Figure S5A & B), highlighting the necessity of capturing non-linear feature interactions for optimal prediction.

### Endogenous Validation of CRISPRi-TEST Hits

We next asked whether off-target effects detected in the screen recapitulate in the native genome. We compared the fitness of sgRNAs that significantly repressed reporter seed-match sites derived from essential genes with that of sgRNAs whose repressed seed-match sites derived only from non-essential genes. sgRNAs that repressed seed-match sites of essential-gene origin showed significantly greater fitness depletion (Figure 4A, left), indicating that off-target hits from the screen are enriched for genuine physiological effects in the native genome.

**Figure 4.**
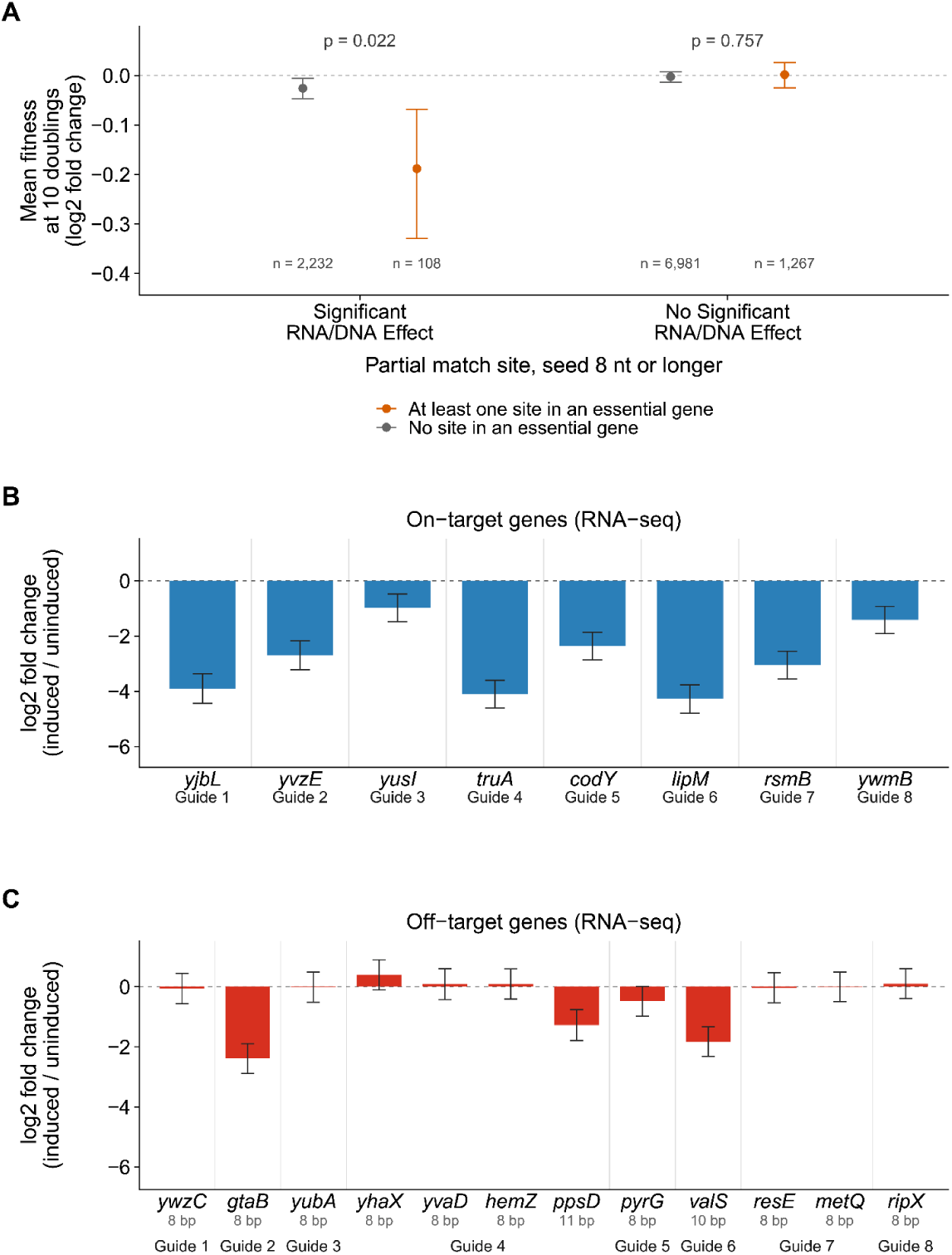
Evaluation of off-target activity in the endogenous genome. (A) Fitness impact of sgRNAs whose perfect-match target lies in a non-essential gene, grouped by whether their predicted off-target sites fall in essential genes. Off-target sites are partial matches with a seed match of 8-nt or longer; a site was called repressed when its RNA/DNA log2 fold change was below −0.5 at an adjusted p below 0.05, and not repressed when it was measured but did not meet that threshold. sgRNAs carrying at least one repressed site are plotted at left, colored by whether any of those repressed sites lies in an essential gene (orange left) or none does (gray left). sgRNAs with no repressed site are plotted at right, colored by whether any of their measured, non-repressed sites lies in an essential gene (orange right) or none does (gray right). Each sgRNA is in one group only. Points are group means of the fitness log2 fold change at 10 doublings with 95% bootstrap confidence intervals, and p values are Welch’s t-tests of the difference in means. (B and C) Validation rates of screen-identified on-target (B) and off-target (C) repression at endogenous genomic loci measured by RNA-seq, demonstrating robust on-target concordance and highlighting the challenge of predicting endogenous off-target activity from linear sequence context alone. Error bars are 95% bootstrap percentile confidence intervals on the group mean.

We next asked whether partial seed matches that showed no significant repression in the screen are similarly inactive in the native genome. Among sgRNAs with no detectable knockdown at any of their partial seed-match sites, fitness was indistinguishable between those whose sites derived from essential genes and those whose sites did not (Figure 4A, right). Seed matches that score negative in the screen therefore appear less likely to drive off-target repression at their native loci.

To validate sgRNA activity at native genomic loci, we performed RT-qPCR and RNA-seq on sgRNA targets exhibiting significant on-target repression and harboring at least one significant off-target effect. All 8 tested on-target sites validated successfully, demonstrating the screen’s reliability in capturing functional sgRNAs (Figure 4B and Figure S6A). By contrast, only 4 of the 11 off-target sites with significant effects from the screen were validated in the endogenous context (Figure 4C and Figure S6B). This lower validation rate suggests that endogenous off-target effects are more difficult to ascertain. Conversely, by pooling RNA-seq data across the 8 sgRNAs tested endogenously, we found that partial seed-match sites showing no significant effect in the screen were largely inactive endogenously, with 97% (28 of 29 sites) not overlapping a differentially expressed gene. Screen-negative sites are therefore unlikely to be active at their native loci, consistent with the fitness comparison above. Although essential-gene-derived seed-match repression tracked with fitness depletion (Figure 4A), we conclude that while screen-identified off-target sites are enriched for activity, predicting their functionality in the native genome remains challenging. These results indicate that modeling off-target behavior requires additional biological features, such as 3D genomic architecture and local transcription elongation rates.

Using the results from our CRISPRi-TEST screen, we can select sgRNAs that minimize fitness dropouts in essential genes while maintaining low off-target activity (Figure 5A and B). To establish a genome-wide panel targeting all protein-coding genes in *B. subtilis* with high on-target efficacy, minimal off-target effects, and reduced fitness dropouts, we implemented a selection algorithm using our CRISPRi-TEST screening data (see Methods, under **sgRNA selection for the final library**). We provide this curated set of sgRNAs for broader community use (Supplementary Table S1).

**Figure 5.**
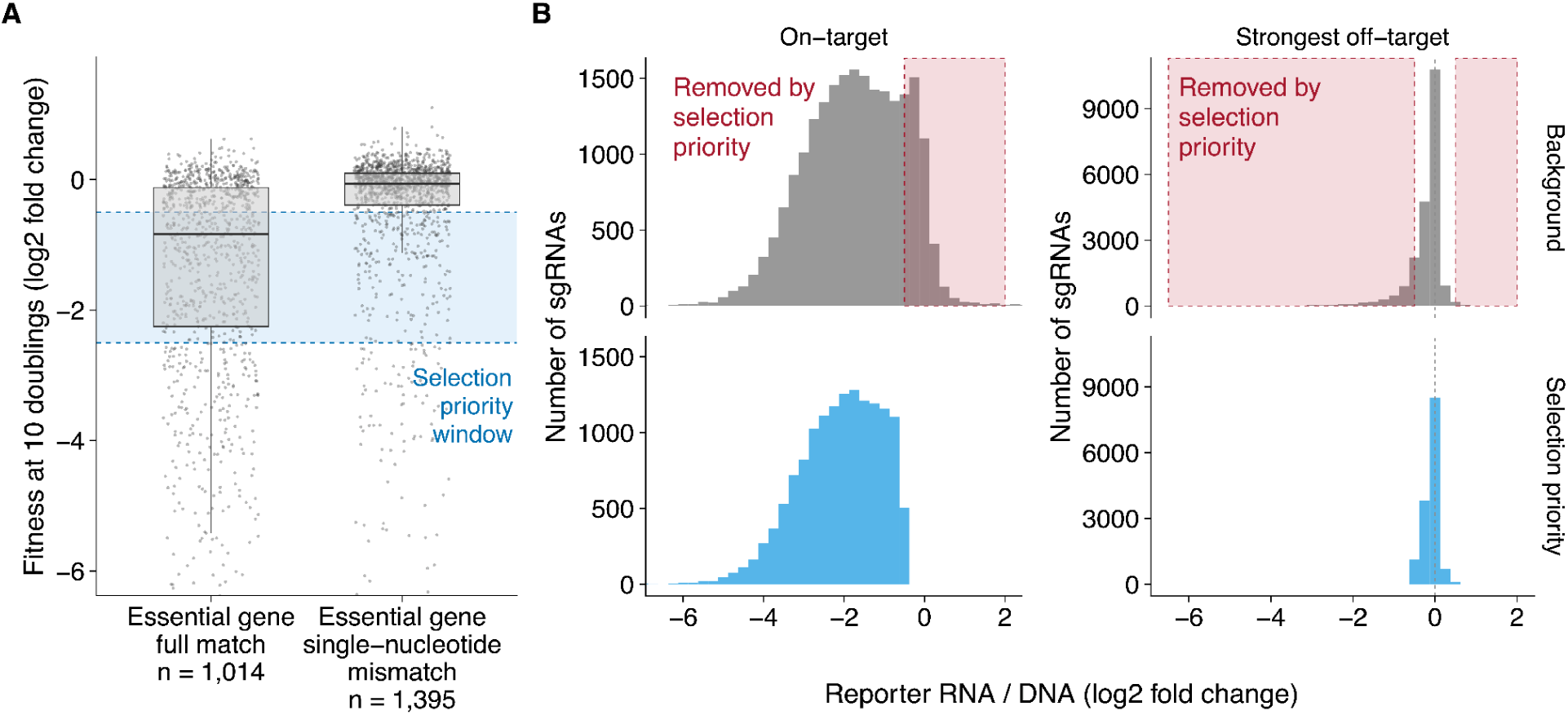
CRISPRi-TEST sgRNA selection strategies for functional genomics. (A) Selection of sgRNAs targeting essential genes within an optimal fitness window to avoid severe library depletion while maintaining measurable knockdown. Boxes show the median and interquartile range, whiskers the furthest sgRNA within 1.5 × IQR; outliers are not plotted. (B) Identification of high-efficacy sgRNAs prioritizing strong on-target repression alongside minimal genome-wide off-target activity.

## Discussion

Here, we present CRISPRi-TEST, a high-throughput platform that identifies sgRNAs with strong on-target efficacy and reduced off-target activity. It does so by encoding each sgRNA/test-site pair on its own reporter transcript. CRISPRi-TEST directly quantifies transcript-level repression across both essential and non-essential target loci, overcoming the inherent limitations of fitness-based screens. Furthermore, CRISPRi-TEST provides a scalable, pooled framework to systematically evaluate off-target transcript repression genome-wide.

By analyzing our comprehensive dataset, we identified key sequence features governing both on-target and off-target efficacy. Specifically, we observed that bases closest to the sgRNA transcription start site are strongly enriched for purines. Because most bacterial promoters prefer purines as the transcription start site, we recommend incorporating purines in the initial spacer position to maximize targeting efficiency. An analogous constraint is already standard in eukaryotic CRISPRi, where genome-scale libraries fix a 5’ G at the first spacer position to ensure efficient transcription initiation from the Pol III U6 promoter^2,7^. By contrast, predictive features for off-target activity were less pronounced; however, an increased frequency of guanine residues proximal to the PAM site (particularly at position 20) correlated with stronger off-target repression. This observation is similar to previous CRISPRi off-target studies in mammalian cells, which also reported an enrichment of guanines near the PAM site^18,22^. Leveraging these sequence determinants across thousands of targeted and off-targeted loci, alongside their downstream sequence contexts, enabled us to construct feature-rich models for on-target efficacy and off-target activity and to identify which features most strongly shape each.

Although our computational models account well for on-target efficacy within the loci assayed here, accurately modeling off-target activity remains a major challenge. In particular, sequence-level off-target effects identified in reporter contexts do not always consistently recapitulate across endogenous genomic loci. Addressing off-target binding is especially critical in bacterial CRISPRi, where the vast majority of the genome comprises coding sequence and unintended repression can readily alter baseline physiology. Consequently, future predictive frameworks should consider moving beyond linear sequence features to incorporate higher-order biological and structural context, including 3D genomic architecture, local transcription elongation dynamics, and RNA secondary structure. While developing these advanced predictive models represents a vital direction for the field, the empirical data generated by CRISPRi-TEST provides immediate, actionable guidance for optimized guide selection.

Although we developed CRISPRi-TEST in bacteria, the same method can be extended to mammalian cells. The library would be delivered lentivirally, with test sites and sgRNA barcodes immediately downstream of a reporter transcription start site, where mammalian CRISPRi is effective. Such a design would, however, require suppressing recombination between the sgRNA and barcode/test-site regions, for example by co-packaging the library with excess non-homologous carrier genomes^27–29^.

Crucially, the targeted CRISPRi-TEST selection framework is valuable where guide library size must be constrained. This constraint is acute in high-throughput screens that pair sgRNA perturbations with combinatorial readouts, where library size grows multiplicatively rather than linearly. As sequencing costs continue to fall, large-scale pairwise interaction mapping is poised to become routine, and we envision CRISPRi-TEST as a key enabler of the compact, high-performing guide libraries this exciting frontier will demand. The same logic applies wherever the total number of cells, rather than sequencing depth, sets the ceiling on screen scale. This is the case in bacterial infection models, where host bottlenecks admit limiting numbers of founding bacteria^30,31^, and in organoid systems, where three-dimensional culture yields limited cell numbers^32,33^. Likewise, as functional genomics expands into non-model organisms that lack optimized transformation protocols or are inherently recalcitrant to DNA uptake^34,35^, compact libraries assembled from pre-validated guides substantially lower the barrier to genome-scale interrogation. Ultimately, CRISPRi-TEST is a general strategy for measuring guide performance directly, and its dataset and validated sgRNAs make compact, high-performing CRISPRi libraries an immediate reality.

## Methods

### Computational design of sgRNA library sgRNA selection

sgRNAs were selected as follows. sgRNAs were designed for coding sequences, pseudogenes, and small RNAs. sgRNAs were not designed for tRNAs and rRNAs. Code was adapted from Van Gestel et al. 2021^17^.

sgRNAs with perfect matches to multiple places of the genome were removed. sgRNAs with either a SfiI restriction site (GGCCNNNNNGGCC) found in the sgRNA sequence, PAM sequence, and 20 bp downstream sequence concatenated together or in any of the sgRNA’s off target sequence with its PAM sequence, and 20 bp downstream sequence concatenated together were removed.

The position weight matrices used in Figure 4 from Van Gestel et al. 2021 were used to score guides.

For each gene, we allowed guides to be selected within -40 bp from the gene start site and +10 bp from the gene end site to allow for sgRNAs that may target the promoter/5′ leader region and the stop codon region. We selected sgRNAs using a hierarchical approach, where we obtained sgRNAs from a ranked set of number categories. We prioritized getting as many guides from the lowest numbered category before moving on to the higher number categories. Assume that position 20 is the base adjacent to the PAM. The categories are defined as follows:

1. sgRNAs were required to target the non-template strand of genes. sgRNAs with the following characteristics were ignored: T’s in position 1,2,3 of the sgRNA, A’s in the N of the PAM, A/G in position 20 of the sgRNA, and C/G’s in positions +8 +9 downstream of the PAM. The number of off target sites was required to be less than 5.
2. sgRNAs were required to target the non-template strand of genes. The number of off target sites was required to be less than or equal to 14.
3. sgRNAs were required to target the non-template strand of genes. Gene boundaries were extended by -45 bp from the transcription start site defined by Rend-Seq (see “Deriving 5′ leaders/TSS from Rend-Seq datasets”) and from +40 bp from the gene end. The number of off target sites was required to be less than or equal to 14.
4. sgRNAs were required to target the template strand of genes. sgRNAs with the following characteristics were ignored: T’s in position 1,2,3 of the sgRNA, A’s in the N of the PAM, A/G in position 20 of the sgRNA, and C/G’s in positions +8 +9 downstream of the PAM. The number of off target sites was required to be less than 5.
5. sgRNAs were required to target the template strand of genes. The number of off target sites was required to be less than or equal to 14.
6. sgRNAs were required to target the template strand of genes. Gene boundaries were extended by -45 bp from the transcription start site defined by Rend-Seq (see “Deriving 5′ leaders/TSS from Rend-Seq datasets”) and from +40 bp from the gene end. The number of off target sites was required to be less than or equal to 14.

Furthermore, within each of the six categories listed above, we also prioritized guides selected by sorting the guides in order according to the following characteristics:

1. If guide has a feature target on the opposite strand (0 indicates none, 1 indicates target, ascending order)

2. Number of targets in non-template essential features (ascending order)

3. Number of targets in non-template all features (ascending order)

4. Number of off targets in non-template essential features (ascending order)

5. Number of off targets in non-template all features (ascending order)

6. Score of guide (descending order)

7. Distance to beginning of feature (ascending order)

8. Number of targets in template essential features (ascending order)

9. Number of targets in template all features (ascending order)

10. Number of off targets in template essential features (ascending order)

11. Number of off targets in template all features (ascending order)

The rationale behind the sorting is as follows. For 1. If a guide has a target on the opposite strand, then it is unclear if bidirectional transcription surrounding the dCas9 may hinder binding, so these guides were deprioritized. For 2 and 3, a sgRNA may overlap multiple genome features, we wanted to select sgRNAs that overlapped the minimal number of features. Similarly, if a guide has off target sites, we want guides that perturb the minimal number of off target features. Criteria 8-11 were placed last in the sorting criteria as template strand targeting guides were most likely to have no effect on genome function.

Feature overlap counting included coding sequences, small RNAs, pseudogenes, rRNAs, tRNAs, and the origin of replication (defined as being the first and last 500 bp of the Bacillus subtilis genome).

Essential features included all reported essential genes from Table S3, tab A from Koo et al. 2017^36^ and all essential genes from Subtiwiki (as of March 26 2025). In addition, rRNAs and tRNAs were also included. Lastly, genes specifically important for the reporter library strain, KanR, dCas9, GFP, lacI, and TetR were included as annotated essential features. For all essential genes we extended the feature boundaries by -50 bp from the transcription start site defined by Rend-Seq (see “Deriving 5′ leaders/TSS from Rend-Seq datasets”) and +50 bp from the gene annotated end. Furthermore, the origin of replication was included as an essential feature.

Single-nucleotide mismatched guides were designed for any genes with a fitness of < 0.3 across any condition from the reported fitness observed in Table S4, tab B from Koo et al. 2017. The table reports fitness values for LB at 37°C and relative fitness values for other growth conditions. The relative fitness values for other growth conditions were multiplied by the fitness values for LB to obtain fitness values for all reported growth conditions. Mismatched guides were required to have an efficacy between 0.4 and 0.7. Up to 5 mismatched guides were designed for these genes.

For every guide, a negative control sequence was constructed as a comparison to control for differences in surrounding sequence context and gene knockout from the expressed sgRNA. Negative control sequences were created by mutating the third base of the PAM from a G to either an A, T, or C. The base mutation chosen was the one that minimizes the difference in minimal free energy between the RNA sequence around the original base and the mutated base. The RNA sequence context for calculating the mfe is as follows: 20 bp upstream (TGGCCATATTACCCTGTTAT), barcode, sgRNA target site, PAM sequence, and 20 bp sequence downstream of the PAM, 20 bp downstream (AGATCGGAAGAGCGTCGGCG). For every sgRNA target test sequence and negative control test sequence, and their off target sequences, barcode was attached to distinguish the sgRNA being expressed.

Every sgRNA was tagged with a 10 bp barcode to enable readout of the sgRNA expressed. A previous experiment had tested barcodes in the 3′ UTR of the same reporter gene used in this work and measured barcode effects on RNA stability. This dataset comprises four different sub-libraries. Two sub-libraries had a degenerate barcode in one specific position in the 3′ UTR (position A), but a different fixed 10 bp sequence 23 bp upstream (position B). The other two sub-libraries had degenerate barcodes in position B, but a different fixed 10 bp barcode in position A. For the reporter design in testing barcodes, the entire 3′ UTR of the GFP reporter is 229 bp long. If base 1 is the position of the base immediately downstream after the stop codon, position A is in position 36-45 of the 3′ UTR and position B is in position 69 to 78 of the 3′ UTR. These datasets had 10 mer barcodes which were collapsed to 8 mer barcodes for analyses in determining their effects on RNA stability. The barcodes used for tagging sgRNAs were derived from nonfunctional barcodes, defined as log fold change < 0.2 and DNA count > 200 across all four barcode sublibraries.

To tag the sgRNAs with barcodes, the following was performed. sgRNAs were divided into 50 files. Barcodes were divided into 50 barcode groups. Each sgRNA file was allowed to look for barcodes from one barcode group. The barcodes then had A,T,C, or G appended to both ends of the 8mer to create a 10mer (totaling 290,715 barcodes). In addition, a set of functional barcodes were obtained to avoid functional barcode perturbations in the library design. Functional barcodes were defined as having a p-adj <0.05, log fold change > 1, and DNA count > 200 across any of four sublibraries (totaling 812 barcodes). The algorithm to find optimal barcode/PAM combination is as follows, along with associated details:

● Assume the set of all guides is G, let G_i be a group of guides (out of the 50 groups total).
● Assume the set of all barcodes is B, let B_i be a group of barcodes (out of the 50 groups total).

● Let S be a subset of G_i. S comprises a guide on target site along with its off target sites

● Off targets with the same guide target, PAM, and downstream sequence were combined into the same sequence

● Random PAMs were made by mutating the third “G” of the PAM to either an “A”, “T”, or “C”.

For all seq set S in G_i:

For barcode b in B_i:

For seq s in set S:

For random_pam_j in all random PAMs:

Construct a control seq using s, with random_pam_i and downstream sequence

Construct a test seq using s, along with its PAM and downstream sequence

Check to see if the mutation introduced by random_pam_i causes either the test seq or control seq to have a difference in the number of functional kmers in a sliding nucleotide window across the same positions

Store the number of functional kmer changes

If the number of functional kmer changes is zero, store random_pam_i in random_pam_use

If the number of random PAMs in random_pam_use is zero, store all the random_pam_i as random_pam_use.

For random_pam_j in random_pam_use:

Construct control seq using s, random_pam_j, and b Construct test seq using s, native pam, and b

Get mfe change percent between test seq and control seq

If the mfe change is zero, keep random_pam_j and break out the loop

If no random pam was stored yet, keep random_pam_j with the minimum mfe change percent in random_pam_group

If minimum mfe change difference across all seq s in set S is < 0.01:

Store b for use for seq set S and store random_pam_group for use, break out of barcode loop

If I did not find a b and random_pam_group that has mfe change < 0.01, store the maximum mfe diff across all s in set S.

If a barcode and random pam vector has not been stored yet for the S, Keep the barcode/random pam vector with the minimum maximum mfe diff across all barcodes

For the design, we combined two oligo pools. The first oligo pool contained ∼1,000 misdesigns in which the barcodes of some target sgRNAs were the same as the negative controls. The misdesigns also included cases where sgRNAs overlapped 5′ leaders and the first 10 amino acid positions of genes - we had excluded these for the purpose of another work that will have sgRNAs expressed in settings where genome-wide 5′ leaders and first 10 amino acid positions are included in a reporter design. We did not want sgRNAs to target the reporter gene. These misdesigns were redesigned in a second oligo pool (following the same method described above) to ensure no barcode conflict. The two oligo pools were combined for PCR amplification (see **sgRNA library vector assembly** in Methods) so that the smaller second pool is proportional to the expected proportions had both pools been in the same pool and all unique sequences uniformly distributed.

Across two oligo pools, in total, 205,354 sequences were synthesized. Furthermore, we designed 2,000 random sequence sgRNAs (see **Design of negative control sgRNAs**). Misdesigned oligos from the first pool were excluded from computational analyses.

### Deriving 5′ leaders/TSS from Rend-Seq datasets

5′ leaders were derived from Rend-Seq^37^ datasets from Bacillus subtilis grown in LB, MCCG (with rifampicin at time point 0), and MOPS maltose. z-scores were calculated in the same way as Lalanne et al. 2018 to generate an initial set of 5′ peaks (based off of z-score cutoff of 12). Peak shadows were removed, and z-scores were calculated again on the shadow removed reads. A threshold of 12 was used as the cutoff for a 5′ peak. Then, the genomic interval from the 5′ peak to the beginning of the closest gene was defined as the 5′ leader. In addition, if a 5′ leader was very long (> 500 bp) and contained a proportion of zeros greater than 20%, it was removed as these were likely to be not true 5′ leaders.

### Design of negative control sgRNAs

#### Non-targeting spacer pool

Two sources of non-targeting 20-nt spacers were combined. The first was a set of 1,000 Bacillus subtilis CRISPRi negative control guides reported by Hawkins et al. 2020^38^. The second was generated de novo: 10,000 unique random 20-mers were drawn base by base at the base composition of the *B. subtilis* genome (A and T at 0.28, G and C at 0.22 each) and aligned against two references. The first was the Escherichia coli K-12 genome, in which the oligo library is propagated; the second was the B. subtilis genome carrying the GFP reporter and the dCas9 expression construct. Any sequence aligning to either reference with three or fewer mismatches was discarded, leaving 6,066 sequences, of which the first 1,000 were used. Including the reporter and dCas9 constructs in the alignment step ensures that control guides cannot bind the episomal elements of the system as well as the chromosome.

The two sets were pooled, deduplicated and screened for sequences that would interfere with synthesis or cloning: any spacer containing an undetermined base, or containing two GGCC motifs separated by five nucleotides on either strand (SfiI restriction site), was removed. This gave a pool of 2,000 non-targeting spacers; the two sources contributed no sequences in common.

#### Control oligo construction

Control oligos were not synthesized as isolated spacers but as copies of real library members. Each of 2,000 control oligos was made by taking a sgRNA already selected for the library and replacing only its spacer with a non-targeting sequence from the pool, leaving the barcode architecture, the constant regions, and the target site with its PAM and flanking sequence in the reporter 3′ UTR exactly as they were. Donor guides were drawn by cycling through target loci in random order and sampling one guide per locus without replacement, so that control oligos are distributed evenly across loci and no real guide was used as a donor more than once. Because each control differs from a real library member only in the identity of the expressed sgRNA, this design isolates the dCas9-dependent effect of silencing from every sequence-intrinsic contribution of the oligo itself.

#### Two control classes

Every oligo in the library, targeting or control, was synthesized as a pair: a test construct, and a reference construct identical to it except for a single-base substitution at the third position of the PAM that prevents dCas9 binding. The 2,000 non-targeting control oligos were divided equally into two classes, which differ in the PAM of the test construct.

In the first class the test construct kept the intact PAM of the guide it was copied from. The pair is therefore built exactly as a targeting guide’s pair is, with a test construct carrying a functional PAM and a reference construct in which that PAM is disrupted. It differs only in that the expressed sgRNA matches nothing in the genome or the construct.

In the second class the PAM of the test construct was mutated before the pair was made, so neither the test nor the reference construct can be bound by dCas9 whatever sgRNA is expressed. The substitution placed in the reference construct was chosen to differ from the one already in the test construct, so the two members still differ by a single base. Which 1,000 of the 2,000 oligos were disrupted in this way was determined by the randomized construction order, so the split between the classes is unbiased with respect to locus.

Both classes were carried through oligo synthesis, barcoding and sequence generation alongside the targeting guides.

### Experimental methods

All oligonucleotide sequences used in this study are listed in Supplementary Table S2.

#### Reporter/strain description

The GFP reporter consists of a Superfolder GFP open reading frame that is under the control of a Ptet promoter that is induced by aTc. This reporter is integrated into the lacA locus. The degenerate barcodes (10 bases) are in the 3′ UTR of GFP.

The sgRNA target site is 891 bp downstream of the transcription start site. The entire 3′ UTR of the GFP reporter is 229 bp long, and if base 1 is the position of the base immediately downstream after the stop codon, the sgRNA target site with the sgRNA barcode is in position 69 to 121 of the 3′ UTR.

The sgRNA library is first assembled into a background vector (into guide_rna_background_vector). Subsequently, the sgRNA library vector is restriction digested and purified linearized portion containing the sgRNA. A linearized Superfolder GFP construct is then inserted between the sgRNA and the sgRNA target sites.

Furthermore, the strain background is Bacillus subtilis 168 with dCas9 integrated into the *amyE* locus and a comK cassette inducible with aTc in the *lacA* locus. The dCas9 has a modified pHyperSpank promoter (weaker than the original pHyperSpank) which is inducible by IPTG. The modified promoter was used because it was found to cause less essential gene sgRNA dropout.

### sgRNA library vector assembly

guide_rna_background_vector was linearized using PCR. 32 reactions of 25 μl each were set up using the NEBNext® Ultra™ II Q5® Master Mix, 1 ng of the plasmid, and the primers oJX8_linearize_utr_5_gblock_F (1 μM) and oJX9_linearize_utr_5_gblock_R (1 μM). The following cycling conditions were used: 98°C for 2 min, 20 cycles (98°C for 10 s, 72°C for 15 s, 72°C for 5 min), 72°C for 5 min. The 32 PCR reactions were then pooled and the background vector was depleted by addition of 16 μl of DpnI and incubation for 2 hours at 37°C. The products were then purified via a 1X left-side SPRI and eluted in 100 μl water.

The Twist oligo library containing the sgRNA sequences were amplified via PCR using primers oJX6_guide_RNA_amp_3_F (1.5 μM) and oJX7_guide_RNA_amp_R (1.5 μM), and 0.8 ng of the oligo in 96 100 μl reactions. The following cycling conditions were used: 94°C for 2 min, 10 cycles (98°C for 10 s, 58°C for 30 s, 68°C for 45 s), 68°C for 5 min. The reactions were SPRI cleaned using a 1.8X left-side SPRI. For the SPRI elution step, 200 μl water was added to each well in the first column of the plate and then pipetted down the columns to elute the rest of the wells. The total elutions (∼1.6 mL) were pooled, split into 4 eppendorf tubes and each eppendorf volume was further cleaned with a 1.5X left-side SPRI, then combined and eluted in 100 μl total water.

The amplified product was assembled into the vector backbone using 3 separate Gibson Assembly reactions. Each reaction contained 500 ng of linearized guide_rna_background_vector, 15.98 ng of the sgRNA oligo library (1:1 backbone insertion ratio), and the Gibson Assembly Master Mix in a 22.5 μl reaction. The reaction was incubated at 50°C for 30 minutes. The assembled product was then purified via a 0.8X left-side SPRI and eluted in 15 μl water.

The 15 μl elution was split into 6 2.5 μl volumes, each of which was transformed into 50 μl of NEB 10-beta Electrocompetent *E. coli* via electroporation using 2kV. 947.58 μl of recovery media was added and the electroporated cells were recovered for 1 hour. Per electroporation, 1 mL additional recovery media was added and the cells were split into 2 separate aliquots, each containing 1 mL, and recovered for 1 hour. Each aliquot was expanded in 25 mL of LB with 100 μg/mL carbenicillin. The electroporated library was grown for 14-15 hours at 225 rpm. The cells were spun down at 3220 rcf for 15 minutes at 4°C. Plasmids were extracted using the ZymoPURE II Plasmid Maxiprep Kit (2 columns were used for the entire library). Dilution plating estimated a complexity of ∼2.5 x 10^8^ transformed cells.

The assembled library then was digested with SfiI (NEB, R0123S). A 200 μl reaction was set up with 10 μl SfiI, 10 μg of the library, and 10 μl of the helper oligo (at ∼410 ng/μl) and digested at 50°C for 2 hours.

To isolate the linearized vector and separate from uncut plasmid and plasmid doublets, a 0.75% agarose gel was cast with 2.5 μg of DNA put into each well (4 wells). The gel was run at 100V for 2 hours. For each well, a band corresponding to the linearized vector was cut. Each gel piece was split approximately into 1/3^rd^ (12 tubes total) and processed using the Zymoclean Large Fragment DNA Recovery Kit (Zymo Research, D4045) to recover the linearized vector. Each 1/3^rd^ gel piece was incubated with 1 mL buffer ADB from the kit. For the kit washes, 600 μl of Wash buffer was used instead of 200 μl. Each gel piece sample processed was eluted in 20 μl of 70°C prewarmed elution buffer. The elutions were then pooled and a 1.8X SPRI cleanup was performed on the pool using 3X 80% ethanol washes. These modifications were made to maximize recovery and further remove residual kit buffers.

### Extraction of GFP sequence

The plasmid containing Superfolder GFP was digested with I-SceI (NEB, R0694S) in a 1.2 mL reaction with 80 μl I-SceI, 40 μg of the vector at 37°C for 2 hours. The digest was then cleaned using a 2X left-side SPRI and eluted in 100 μl water. In the elution the SPRI beads were kept for the following step.

The digest yielded two products – a ∼1 kb product with GFP and another ∼6.5 kb product resulting from the vector. To isolate the GFP vector from the backbone, a specialized SPRI was performed following Stortchevoi et al. 2020^39^. 40 mL of 0.5 M MgCl₂ 5% Polyethylene glycol (PEG) solution was made by mixing 20 mL of 1M MgCl₂ (ThermoFisher Scientific, AM9530G), 5 mL 40% PEG solution (Sigma-Aldrich, P1458-25ML), and 15 mL of water. This specialized SPRI was performed by adding 18 μl MgCl₂ PEG solution to 100 μl of the solution (containing beads) mixing and incubating for 15 minutes, then following the rest of the left-side SPRI protocol normally. This step was repeated 2 times to deplete the vector backbone. The final product was eluted in 35 μl water.

### Merging of sgRNA library vector and 5′ UTR vector

The following method is used to describe the assembly of the sgRNA library vector with Superfolder GFP. The vector was assembled using the NEBuilder Hifi DNA Assembly Master Mix with 500 ng of the SfiI digested sgRNA library vector and 198.17 ng of the linearized Superfolder GFP construct (1 to 3 vector to insert ratio) in a 100 μl total volume reaction and incubating at 50°C for 30 minutes. The resulting digest was then cleaned by 1X left-side SPRI and eluted in 25 μl.

The 25 μl elution was then digested with SfiI to remove potential religated backbone vectors using 1 μl of SfiI and 2 μl of the helper oligo (at ∼410 ng/μl) in a 50 μl reaction at 50°C. This digest was then purified by a 1X left-side SPRI and eluted in 50 μl.

Linearized products were removed using a RecBCD digest on the entire elution. 1 μl RecBCD and 1 mM ATP were used in a 100 μl reaction incubated for 1 hour at 37°C. The reaction was then cleaned by a 1X left-side SPRI and eluted in 10 μl water.

The 10 μl elution was split into two 5 μl volumes, each of which was transformed into 100 μl of NEB 10-beta electrocompetent cells via electroporation using 2kV. 895 μl of recovery media was added and the electroporated cells were recovered for 1 hour. Per electroporation, 1 mL additional recovery media was added and the cells were split into 2 separate aliquots, each containing 1 mL, and recovered for 1 hour. Each 1 mL was put into 625 mL LB with carbenicillin (100 μg/mL) in a 2.8 L flask and grown for ∼14 hours. The resulting cells (2.5 L total per plasmid type split across 4 flasks) were then spun down in batches, with each spin occurring at 6000 rpm for 6 min. Plasmids were extracted using the ZymoPURE II Plasmid Gigaprep Kit (Zymo Research, D4204). Dilution plating estimated a complexity of 3.77 x 10^8^ for the assembled library.

### Bacillus transformation of barcode libraries

400 μg of the library vector was first linearized with 100 μl I-CeuI (NEB, R0699L) in a 5 mL reaction for 3 hours at 37°C.

To transform into *B. subtilis*, two colonies of dCas9_1 (168 strain with dCas9 integrated at the *amyE* locus and a comK cassette inducible with aTc in the *lacA* locus) were picked and grown in separate 2.8L flasks containing 550 mL LB. Each colony was then grown until the cell density OD reached ∼1-1.2. Then 1.1 mL of aTc (10 μg/mL, in ethanol) was added to each flask and the cultures continued to grow for an additional 1 hour 40 minutes. Afterwards, per colony flask, two 50 mL cultures were spun down at 3220 rcf for 6 minutes at room temperature and the media was discarded and resuspended with 25 mL of pre-warmed 37°C LB. The 25 mL of resuspended culture was aliquoted into 25 mL of LB with ∼1.25 mL of the I-CeuI digested DNA in a 1 L flask. Each 1 L flask was then grown for 10 hours. Afterwards, 10 μl of the culture from each flask was aliquoted for dilution plating and the remaining volume was put in 520 mL LB with 5 μg/mL kanamycin in a 2.8 L flask. The cultures (four flasks total) were grown for ∼6.5 hours. The two flasks from each original colony were pooled and frozen in ∼20-30 glycerol stocks with 0.625 mL culture and 0.375 mL 40% glycerol in each tube.

### Collection of RNA and DNA from frozen stocks

One aliquot from each of the two colony glycerol stocks was thawed. The two aliquots were then pooled and grown in 560 mL LB in a 1L flask for ∼3 hours until OD 0.2-0.4. Three 2.8L flasks per target timepoint (9 total flasks) were prepped, each containing 560 mL LB with 5 μg/mL Kanamycin and 20 ng/mL aTc. Each of the prepared 9 flasks were seeded so that an OD of 0.2-0.4 was reached after the desired target doubling (5, 7, or 10). Afterwards, for each flask, two batches of 12 mL of culture were aliquoted into 15 mL tubes on ice for subsequent DNA extraction. For RNA extraction, 39 mL of culture was aliquoted into 6 mL of Phenol Stop solution (2% Phenol (Sigma-Aldrich, P4557-100ML), 0.01M EDTA, 60% EtOH) in a 50 mL tube. All tubes were then spun down at 3220 rcf at 4°C for 5 minutes. The tubes were then stored in -80°C.

Genomic DNA was extracted using the Monarch® Spin gDNA Extraction Kit (NEB, T3010S). Thawed bacteria were then resuspended with 100 μl 50 mM Tris-Cl, 0.5 mM EDTA pH 7.5. 10 μl of T4 Lysozyme (NEB, P8115) was then added and incubated for 5 minutes at room temperature. Subsequently, 10 μl of Proteinase K (NEB, P8107S) and 100 μl of Tissue Lysis Buffer were added and incubated at 56°C for ∼25-30 minutes in a thermal mixer at 1400 rpm. 3 μl of RNase A was then added, vortexed, and incubated for 5 minutes at 56°C at 1400 rpm. The sample was then subsequently processed using the “Genomic DNA binding and elution steps” from NEB’s “Protocol for Genomic DNA Extraction from Gram-positive Bacteria using NEBExpress® T4 Lysozyme (NEB #P8115) and the Monarch Spin gDNA Extraction Kit (NEB #T3010)” (https://www.neb.com/en-us/protocols/2023/09/20/protocol-for-genomic-dna-extraction-from-gram-positive-bacteria-using-nebexpress-t4-lysozyme-neb-p8115-and-the-monarch-genomic-dna-purification-kit-neb-t3010#genomic).

RNA was extracted as follows. The cells were thawed and mixed with 300 μl of TE with 30 μl T4 Lysozyme (NEB, P8115) and incubated for 5 minutes at room temperature. 2 mL of RLT/ β-mercaptoethanol (Sigma-Aldrich, M6250-100ML) solution were added and vortexed. 2 mL of 70% ethanol was then added and vortexed. The resulting ∼4.3 mL of lysate was then processed using the subsequent manufacturer steps from the Qiagen RNeasy Midi Kit (Qiagen, 75144) (refer to “RNeasy Midi/Maxi Protocol for Isolation of Total RNA from Animal Cells” from the RNeasy® Midi/Maxi Handbook). The sample was eluted in 150 μl and 1 μl of SUPERase•In RNase Inhibitor (ThermoFisher Scientific, AM2694) was added to the sample and frozen.

### Construction of RNA/DNA libraries

For each replicate, 30 μg of RNA was incubated in DNase digest with 4 μl Turbo DNase (ThermoFisher Scientific, AM2238) in a 100 μl reaction at 37°C for 30 minutes. The reaction was then inactivated by adding 3.09 μl 0.5M EDTA (0.015M final concentration) (ThermoFisher Scientific, AM9260G) and incubated at 75°C for 10 minutes. The samples were then purified via a 1.8X left-side SPRI using RNA SPRI beads (Aline Biosciences, C-1005-500) and eluted in 30 μl. 1 μl of SUPERase•In RNase Inhibitor was added to the elution. Per sample, 15 μg of RNA was then used for Reverse Transcription following Superscript III (ThermoFisher Scientific, 18080044) using random hexamer primers (400 ng) in a 120 μl reaction. The 120 μl was split into two 60 μl reactions and incubated at 50°C for 1 hour. Each 60 μl reaction was then inactivated by adding 12 μl 1M NaOH (diluted from MilliporeSigma, 72068-100ML) and heated at 95°C for 5 minutes. Then, 12 μl 1M HCl (Fisher Scientific, SA48500) was added to neutralize the reaction. The resulting reaction was then cleaned by a 1.8X left-side SPRI and eluted in 30 μl H2O. The two 30 μl eluted reactions from each sample were then pooled.

qPCR on the cDNA was then performed with 1.5 μl of sample, primers oJX136_lib_amp_guide_UMI_nextera_R (0.5 μM) and oJX134_MPRA_lib_amp_utr_no_UMI_R (0.5 μM), and 1.7 μl of SYBR Green I (ThermoFisher Scientific, S7563) diluted 1:10000 using the NEBNext® Ultra™ II Q5® Master Mix in a 10 μl reaction to estimate cDNA amount via cycle thresholds. All samples had a cycle threshold between 8-12. 1.5 μl of DNase-digested RNA from all replicates were also run using the same qPCR setup on the same plate to assess residual plasmids, none were detected (RNA cycle thresholds for all samples were greater than 26).

Two PCRs were then used to build the final libraries for both DNA and cDNA from the reverse transcriptase reactions. The first PCR uses two cycles to add unique molecular identifiers and sequencing adapters. The second PCR completes the addition of the sequencing adapters and adds sequencing indices. For the first PCR, for DNA, 3 μg of genomic DNA was used. For the cDNA, 52 μl of the 60 μl elution was used. Each 3 μg DNA sample was split into 3 separate 100 μl PCR reactions. Each 52 μl cDNA sample was split into 3 separate 50 μl PCR reactions. Each PCR reaction used the NEBNext® Ultra™ II Q5® Master Mix with primers oJX136_lib_amp_guide_UMI_nextera_R (0.5 μM) and oJX134_MPRA_lib_amp_utr_no_UMI_R (0.5 μM). The following cycle conditions were used: 98°C for 1 min, 2 cycles (98°C for 10 s, 66°C for 30 s, 72°C for 1 min), 72°C for 2 min. The PCRs for each sample were then cleaned using a 1.8X left-side SPRI. The 3 separate PCR reactions were combined and eluted into 100 μl water. The sample was then cleaned using a 1.8X left-side SPRI again to remove residual primers from the first PCR and eluted in water. Greater than 90% of the elution was then carried over to the 2nd PCR. This PCR also consisted of 3 separate PCR reactions (100 μl reaction volume for DNA samples and 50 μl reaction volume for cDNA samples) with the elution split evenly across the 3 reactions. Each PCR reaction used the NEBNext® Ultra™ II Q5® Master Mix primers Element_index_read_1 (0.5 μM) and Element_index_read_2 (0.5 μM). The following cycle conditions were used: 98°C for 30 s, 2 cycles (98°C for 10 s, 72°C for 30 s, 72°C for 30 s), 72°C for 2 min. The 3 separate PCR reactions were then cleaned using a 1.8X left-side SPRI, combined and eluted in 100 μl water. A double-sided SPRI to deplete residual genomic DNA was then performed using 0.5X right-side SPRI to remove large fragments, followed by a 1.8X left-side SPRI and eluted in 35 μl water.

The samples from all replicates were then pooled by concentration to ensure equal representation and sequenced on an Element Aviti system using 2x150 bp sequencing.

### Endogenous genome validation of sgRNA on-target/off-target effects

Oligos containing sgRNAs were ordered from IDT. sgRNA oligos were amplified via PCR using primers oJX6_guide_RNA_amp_3_F (0.5 μM) and oJX7_guide_RNA_amp_R (0.5 μM), and 1 ng of the oligo in a 25 μl reaction. The following cycling conditions were used: 98°C for 2 min, 10 cycles (98°C for 10 s, 61°C for 15 s, 72°C for 45 s), 72°C for 5 min. The reactions were SPRI cleaned using a 1.8X left-side SPRI and eluted in 30 μl.

The amplified product was assembled into the vector backbone using a Gibson Assembly reaction. Each reaction contained 25 ng of linearized guide_rna_background_vector (see **sgRNA library vector assembly)**, 3.27 ng of the sgRNA oligo library (1:5 backbone insert ratio), and the Gibson Assembly Master Mix in a 10 μl reaction. The reaction was incubated at 50°C for 30 minutes. Then 20 μl of water was added to the reaction. The assembled product was then purified via a 0.55X left-side SPRI and eluted in 10 μl water.

The reaction was then used to transform into *E. coli* with the Mix & Go! Competent Cells - DH5 Alpha (Zymo Research, T3009). The transformed cells were plated on LB agar plates with carbenicillin (100 μg/mL) and incubated overnight at 37°C to derive colonies. Clones were grown up and sent to Plasmidsaurus for sequence verification. Clones without mutations had plasmids extracted using the Zyppy Plasmid Miniprep Kit (Zymo Research, D4019).

Next, 120 ng of the plasmid was first linearized with 0.5 μl I-CeuI (NEB, R0699L) in a 25 μl reaction for 3 hours at 37°C. To transform into *B. subtilis*, a colony of dCas9_1 (168 strain with dCas9 integrated at the amyE locus and a comK cassette inducible with aTc in the lacA locus) was picked and grown in a 150 mL flask containing 15 mL LB at 37°C. Each colony was then grown until the cell density OD reached ∼1-1.2. Then aTc (10 μg/mL, in ethanol, diluted to 20 ng/mL final concentration) was added to each flask and the cultures continued to grow for an additional 2 hours. Afterwards, 10 μl of the I-CeuI-digested DNA was added to 100 μl of cells and the cultures were grown for an additional 1.5 hours in a roller drum. The cells were then plated on LB agar plates with Kanamycin (5 μg/mL) and incubated overnight.

Clones from the plate were grown up, frozen in glycerol stocks. Cell pellets were also collected and genomic DNA was extracted using the Monarch® Spin gDNA Extraction Kit (NEB, T3010S) (see **Collection of RNA and DNA from frozen stocks**). DNA was sent to Plasmidsaurus for sequence verification. Clones with no mutations in the sgRNAs and its regulatory regions were retained.

For each sgRNA target, bacteria were streaked on LB agar plates with Kanamycin (5 μg/mL) and colonies were picked and grown in 50 mL LB + Kanamycin (5 μg/mL) until OD ∼0.2-0.4. 250 mL flasks containing 50 mL LB + Kanamycin (5 μg/mL) + IPTG (1 mM) were prepared for the IPTG-induced samples and 250 mL flasks containing 50 mL LB + Kanamycin (5 μg/mL) were prepared for the no-IPTG samples. Then the flasks were seeded so that each flask contained 1.56 x 10^5^ cells/mL to ensure 10 doublings into exponential phase. The cells then went through 10 population doublings until an OD of 0.2-0.4. Afterwards 7 mL of culture was aliquoted into 4 mL of Phenol Stop solution (2% Phenol, 0.01M EDTA, 60% EtOH). All tubes were then spun down at 4000 rcf at 4°C for 5 minutes. The supernatant was then discarded and the tubes frozen at -80°C.

RNA per sgRNA target was extracted as follows. The cells were thawed and mixed with 100 μl of TE with 10 μl T4 Lysozyme (NEB, P8115) and incubated for 5 minutes at room temperature. 350 μL of RLT/β-mercaptoethanol (Sigma-Aldrich, M6250-100ML) solution were added and vortexed. 250 μL of 70% ethanol was then added and vortexed. The resulting ∼700 μL of lysate was then processed following the subsequent manufacturer steps from the Qiagen RNeasy Mini Kit (Qiagen, 74106). The sample was eluted in 30 μl water and 1 μl of SUPERase•In RNase Inhibitor (ThermoFisher Scientific, AM2694) was added to the sample, mixed, and frozen.

For each sgRNA target, 5 μg of RNA was incubated in a DNase digest with 1 μl Turbo DNase in a 50 μl reaction at 37°C for 30 minutes. The reaction was then inactivated by adding 1.55 μl 0.5M EDTA (0.015M final concentration) and incubated at 75°C for 10 minutes. The samples were then purified via a 1.8X left-side SPRI using RNA SPRI beads and eluted in 30 μl. 1 μl of SUPERase•In RNase Inhibitor was added and mixed to the elution. Per sample, ∼1.5 μg to 2 μg of RNA was then used for Reverse Transcription following Superscript III using random hexamer primers (100 ng) in a 40 μl reaction. The reaction was incubated at 50°C for 1 hour. The 40 μl reaction was then inactivated by adding 8 μl 1M NaOH and heated at 95°C for 5 minutes. Then, 8 μl 1M HCl was added to neutralize the reaction. The resulting reaction was then cleaned by a 1.8X left-side SPRI and eluted in 20 μl water.

qPCR on the cDNA was performed with 1.5 μl of sample, forward primers (0.5 μM) and reverse (0.5 μM), and 1.7 μl of SYBR Green I diluted 1:10000 using the NEBNext® Ultra™ II Q5® Master Mix in a 10 μl reaction. Primers used were specific to on-target and off-target genes. gyrA was used as the reference gene in the qPCR. Triplicate qPCR reactions were done per cDNA sample. 1.5 μl of DNase-digested RNA from all replicates were also run using the same qPCR setup to assess residual plasmids, none were detected. Standard curves were made for all qPCR primers tested.

RNA sequencing samples were prepared by using the same RNA that was extracted from the Qiagen RNeasy Mini Kit. Per sample, 1 μg of RNA was first depleted for rRNA using the NEBNext® rRNA Depletion Kit (NEB, E7850L). Library preparation was performed using the NEBNext® Ultra™ II Directional RNA Library Prep Kit (NEB, E7760S).

### Computational analyses of sgRNA library and sgRNA validation experiments

Each timepoint (5, 7, and 10 doublings) had 3 replicate samples. Reads were aligned using Bowtie2^40^, and count tables were generated with custom scripts. We quantified fitness and RNA repression using DESeq2^41^, which leverages replicate variance to calculate fold enrichments and statistical significance (Supplementary Table S3). Specifically, fitness was defined as the ratio of DNA read counts at timepoint 10 relative to timepoint 0. RNA repression was calculated as the ratio of RNA-to-DNA counts for the test target site normalized to the RNA-to-DNA ratio of its corresponding PAM-mutation control.

RNA-seq data was generated by aligning with Bowtie^42^ and differentially expressed genes between the IPTG-induced sample and the no-IPTG induced sample were found using DESeq2. All 16 libraries (8 guides × induced and uninduced) were analyzed jointly in a single negative binomial generalized linear model using PyDESeq2. Each guide was tested in a separate fit of this model. The model included a baseline term for each strain and an induction term shared by all strains, estimated from the six guides with minimal transcriptional responses. It also included guide-specific induction terms for the strongly responding guides and for the guide being tested. Lowly expressed genes were removed using the filterByExpr criteria from edgeR^43^, reimplemented in Python. The tested guide’s induction term was assessed with a Wald test, and p-values were corrected with Benjamini–Hochberg. Genes with an adjusted p < 0.05 and |log₂ fold change| > 1 were called differentially expressed.

For RT-qPCR data, IPTG-induced sample fold enrichment of on-target/off-target gene expression over the no IPTG control was calculated using the Pfaffl method.

### sgRNA selection for the final library

#### Pre-selection exclusions

Before selection, guides designed as controls were set aside. These comprised guides targeting the reporter alone and guides targeting neither a chromosomal gene nor the reporter. Guides whose significant off-target activity overlapped the reporter construct were discarded, because silencing adjacent to the reporter confounds the reporter readout. Each remaining guide was annotated for whether its own target site, or any of its significant off-target sites, overlapped an annotated transcript 5′ end; such guides were avoided wherever possible, since binding at a transcript start can perturb neighboring transcription units.

#### Per-locus selection

The selection algorithm was written to return two guides for every target locus, and each stage below exists to fill that quota for loci the preceding stage left short. Guides were assigned to loci one locus at a time under three selection criteria of descending stringency. The first criterion required a fitness effect that was both statistically significant (adjusted p < 0.05) and of intermediate magnitude, defined as a log2 fold change between −2.5 and −0.5, representing a measurable but sub-lethal cost. The window was chosen in preference to a simple one-sided cutoff so as to keep guides that demonstrably knock down their target without being so strongly depleted that they are lost from the downstream pool. The second criterion relaxed the magnitude constraint, accepting any fitness effect significant at adjusted p < 0.05 regardless of its log2 fold change. The third accepted a reporter effect significant at adjusted p < 0.05 with a log2 fold change below −0.5, that is, in the repressive direction. For each locus, guides were drawn under the first criterion until the quota was met, and the remaining criteria were used only to make up a shortfall.

The three criteria were applied within a three-phase procedure, structured so that the strongest candidates were exhausted before weaker ones were considered. In the first phase, only guides with no significant off-target effect were admitted. Within that phase the three criteria were applied repeatedly: first to guides overlapping a single locus, and then, for loci still short of their quota, to guides overlapping progressively more loci, so that locus-specific guides were used up before promiscuous ones. In the second phase the permitted number of significant off-target effects was raised by one, the three criteria were reapplied to every locus still short, and the threshold was raised again until it reached the maximum observed in the dataset; guides already taken were carried forward so that per-locus counts remained correct across phases. In both phases a guide was additionally required to have a complete off-target tally, meaning that across all of its tested off-target sites none was dropped for insufficient sequencing depth, so that every off-target site of a selected guide had been functionally interrogated. A guide was also required to have no overlap between any of its sites and a transcript 5′ end. Each guide was assigned to at most one locus.

The third phase was a fallback for loci that were still short once every off-target threshold had been exhausted, leaving loci for which no remaining candidate satisfied any of the three criteria under the eligibility requirements above. For these loci all criteria and eligibility requirements were dropped, and the remaining candidates were ranked by number of significant off-target effects, then number of loci overlapped, then overlap with a transcript 5′ end, then reporter effect size, and the highest-ranked were taken. Fallback guides may therefore overlap a transcript 5′ end, carry an incomplete off-target tally, or show no significant effect in either readout; they were recorded as such, and were not counted as acceptable coverage when loci were assessed for redesign below.

Which loci a guide counts as targeting is not a single quantity, so selection was carried out under two definitions of locus assignment and the two results reconciled. The permissive definition assigned each guide to the one gene it had been designed against. The conservative definition instead assigned a guide to every annotated feature its 20 bp binding site overlaps, keeping only those features approached in the same orientation as the guide’s intended target: a feature lying under the same binding site on the opposite strand is contacted on the template rather than the non-template strand, where dCas9 is a much weaker repressor, and was not counted. The conservative assignment was taken as primary, and loci for which it returned fewer than two guides were supplemented from the permissive assignment, excluding ten manually curated loci. This produced 8,722 guide–locus assignments.

### Redesign for under-covered loci

Fallback guides, and guides taken only at the highest off-target thresholds, were not counted toward a locus’s quota. This left 275 loci with fewer than two acceptable guides, for which 374 additional guides were required. New guides for these loci were designed against an updated genome annotation in which genes with misannotated start sites, identified from ribosome profiling, had their start positions refined and transcription-unit boundaries were extended 45 bp upstream and 10 bp downstream, considering both non-template- and template-strand binding, and excluding any spacer already present in the pilot library. Candidates with more than fourteen predicted off-target sites, candidates whose seed region fell within an annotated 5′-end exclusion interval, and candidates lacking a purine near the 5′ end of the spacer were removed.

Remaining candidates were weighted by the empirical probability that the sgRNA fails to repress the reporter gene. These probabilities were estimated from the pilot screen data itself and assigned from the binding strand and the position of the first purine in the spacer: non-template guides with a purine in the first two positions were assigned a failure probability of 0.20, rising to 0.25, 0.50 and 0.60 for purines further into the spacer, and template-strand guides were assigned 0.70. Each value was rounded up from the failure rate measured for its class, so that the weighting understates the efficiency of every guide and the procedure errs toward designing more guides per locus rather than fewer. Each guide contributed a weight equal to the negative natural logarithm of its failure probability, so that a set of guides for one locus has a combined weight equal to the negative log of the probability that all of them fail. One "effective guide" was defined as the weight at which that joint failure probability reaches 5%, and a locus requiring k further guides was assigned a target weight of k times that value. Candidates were added in order of preference, favoring non-template over template binding, earlier purines over later ones, fewer essential and non-essential features hit on target and off target, and positions closer to the 5′ end. Guides were added until the locus reached its target weight, after which any guide whose removal still left the locus above target was pruned, giving a minimal sufficient set. Because even the most favorable guide class contributes less than one effective guide on its own, two or more designed guides were generally required per effective guide: 635 guides were designed in total. For 175 loci no set of eligible candidates could reach the target weight, either because too few candidates survived the filters or because none existed.

### Final library

The final guide set comprised all pilot guides selected under one of the three criteria at an acceptable off-target level (8,331 guides), together with pilot guides for loci that the redesign step could not fill (263 guides), which were retained on the grounds that redesign cannot improve a locus whose candidate guides are already exhausted and that an imperfect guide is preferable to leaving the locus uncovered. This gave 8,594 guides across 4,345 loci.

### Oligo pool

Spacer sequences for the 8,594 selected guides were combined with the 635 redesigned spacers and with 400 non-targeting control guides drawn at random from pilot guides that target neither a chromosomal gene nor the reporter and that showed no significant fitness effect at any timepoint. Each oligo was assigned a unique 8-nt barcode drawn from a set of barcodes shown to have no significant effect in a prior barcode-only screen and not already used in the 5′ UTR library. Oligos were synthesized as a 5′ amplification adapter, the barcode, a 130-nt constant region, the 20-nt spacer, and the 5′ portion of the sgRNA scaffold, giving a final pool of 9,629 oligos.

---

**Figure S1.**
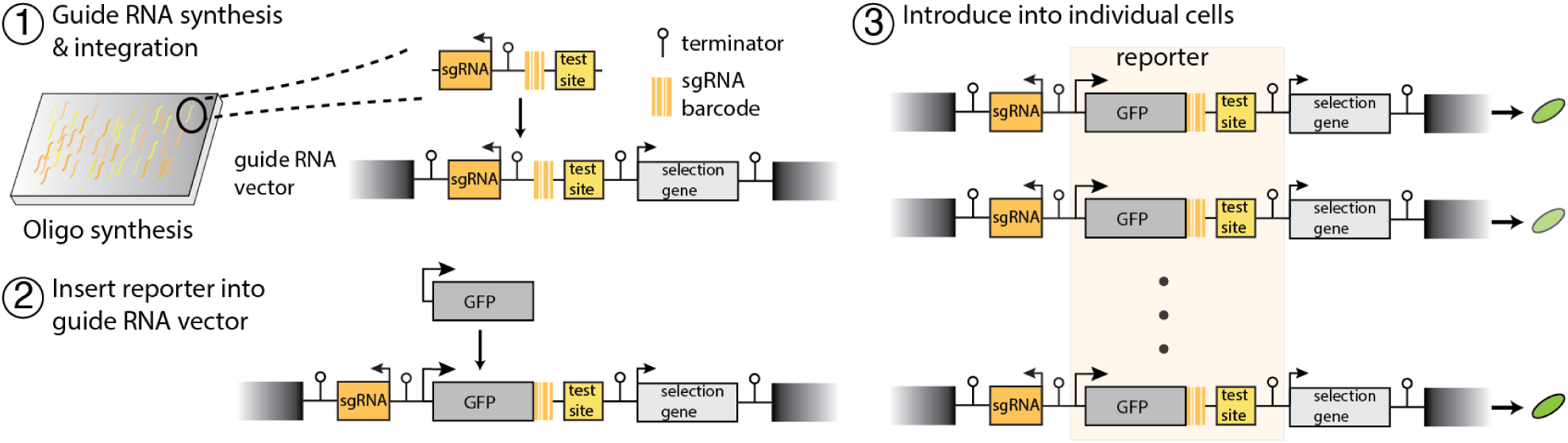
sgRNA library cloning schematic. (1) Guide RNA oligos are first synthesized, then inserted into a plasmid backbone (guide RNA vector). (2) Then, the vector is linearized via restriction digest and the reporter is inserted into the vector between the sgRNA and test site. (3) The sgRNA barcode and test site become part of the 3’ UTR of the reporter. The construct is then introduced into B. subtilis.

**Figure S2.**
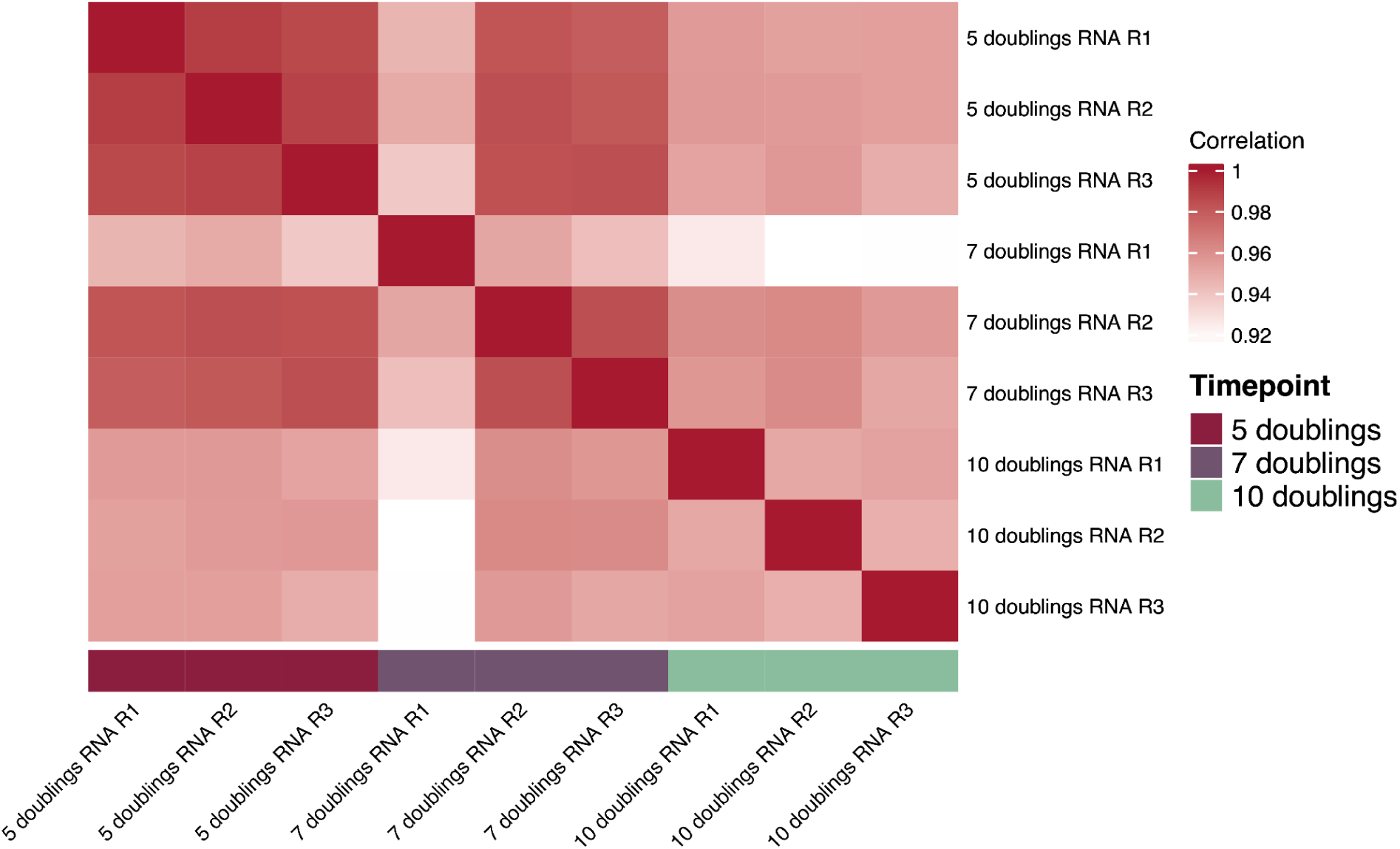
Correlation of RNA sample replicates across time points. Pairwise correlation matrix of normalized RNA counts across biological replicates harvested at 5, 7, and 10 cell doublings, demonstrating high experimental reproducibility across timepoints.

**Figure S3.**
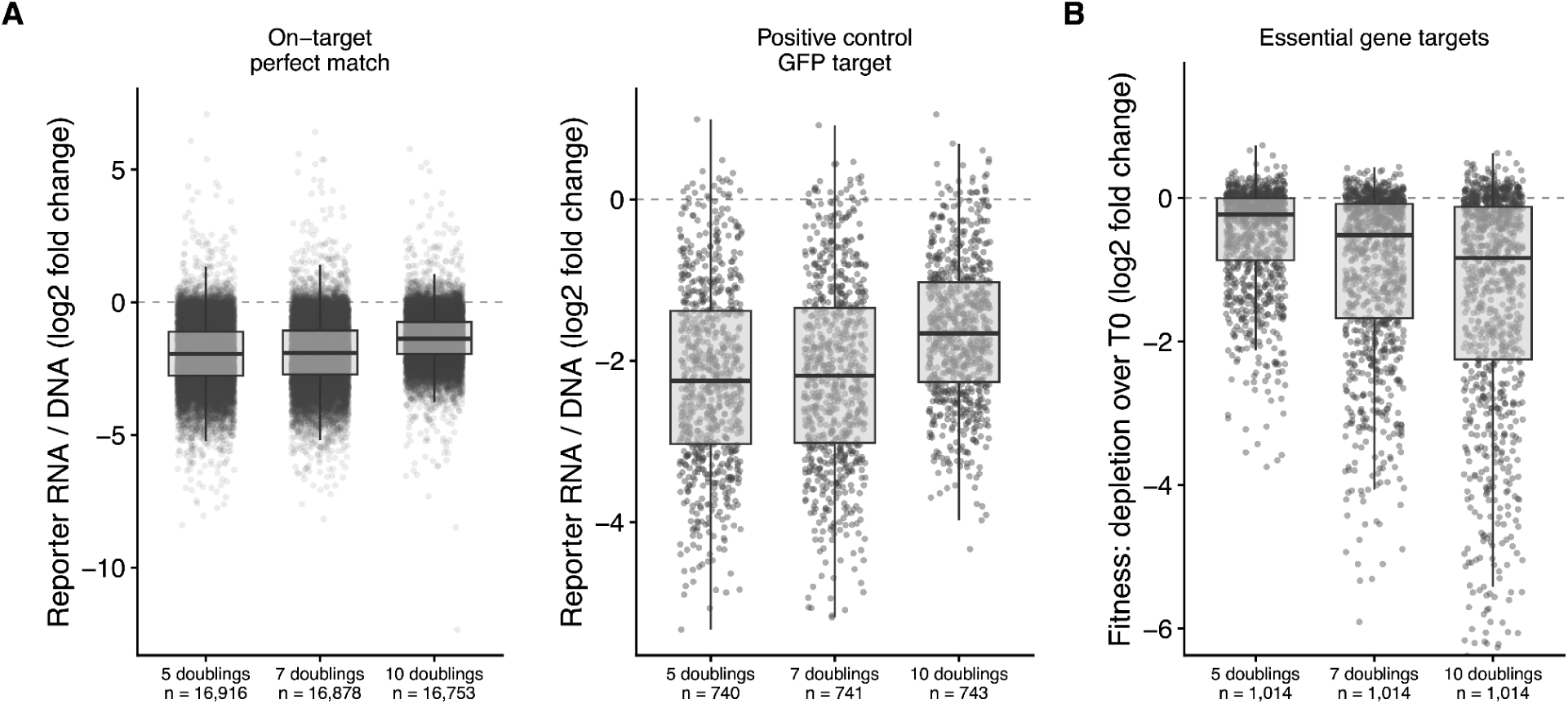
Dynamics of transcript repression and fitness depletion over time. (A) Reporter RNA knockdown measured across 5, 7, and 10 doublings for on-target matches and GFP positive controls, demonstrating peak transcript repression at earlier timepoints. (B) Progressive fitness depletion over time for sgRNAs targeting essential genes. Boxes show the median and interquartile range, whiskers the furthest sgRNA within 1.5 × IQR; outliers are not plotted.

**Figure S4.**
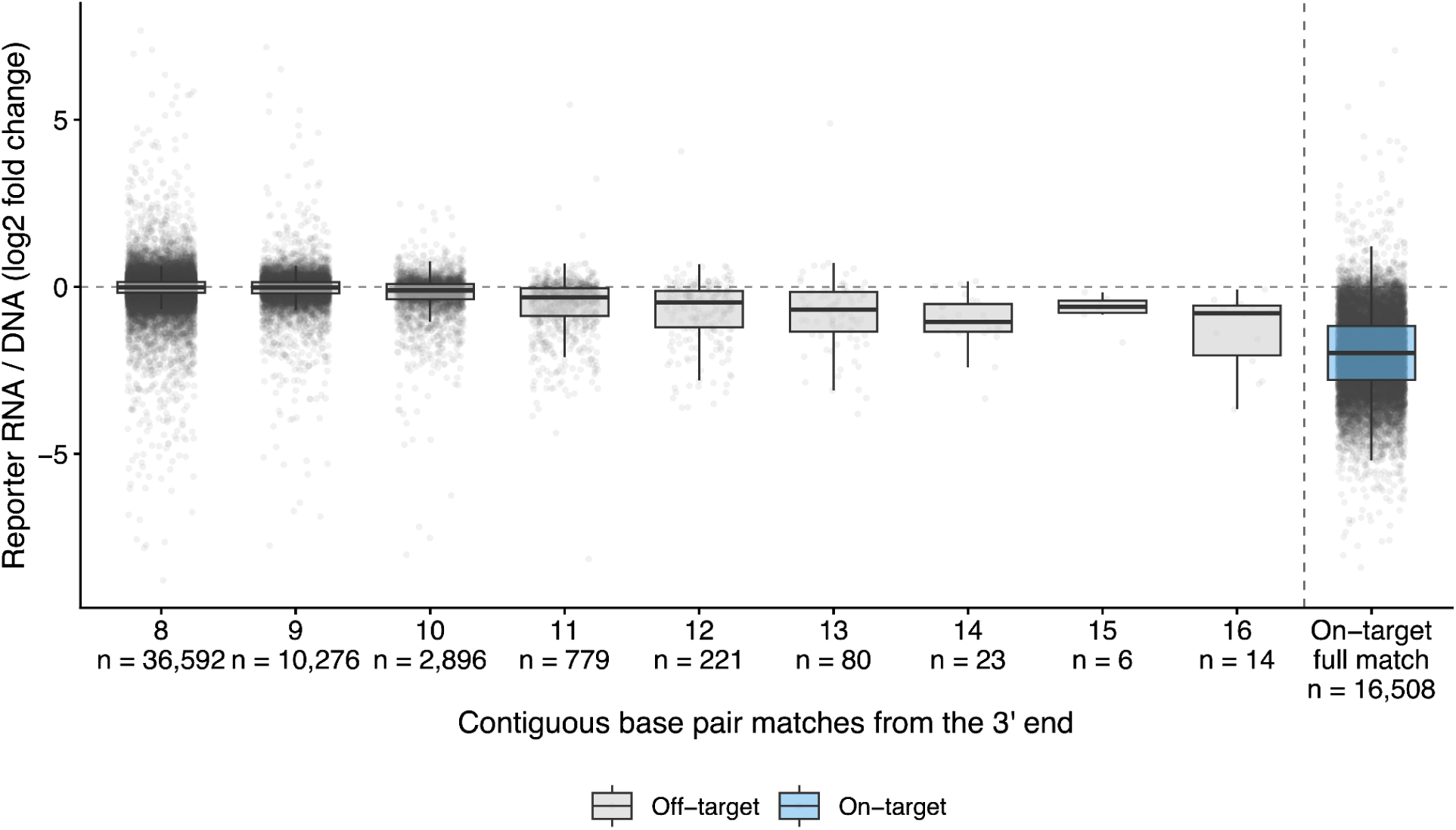
Impact of seed match length on transcript-level off-target repression. Reporter RNA fold changes ordered by the length of contiguous seed matches to the sgRNA, showing increased repression capacity with longer complementary sequence matches. Boxes show the median and interquartile range, whiskers the furthest sgRNA within 1.5 × IQR; outliers are not plotted.

**Figure S5.**
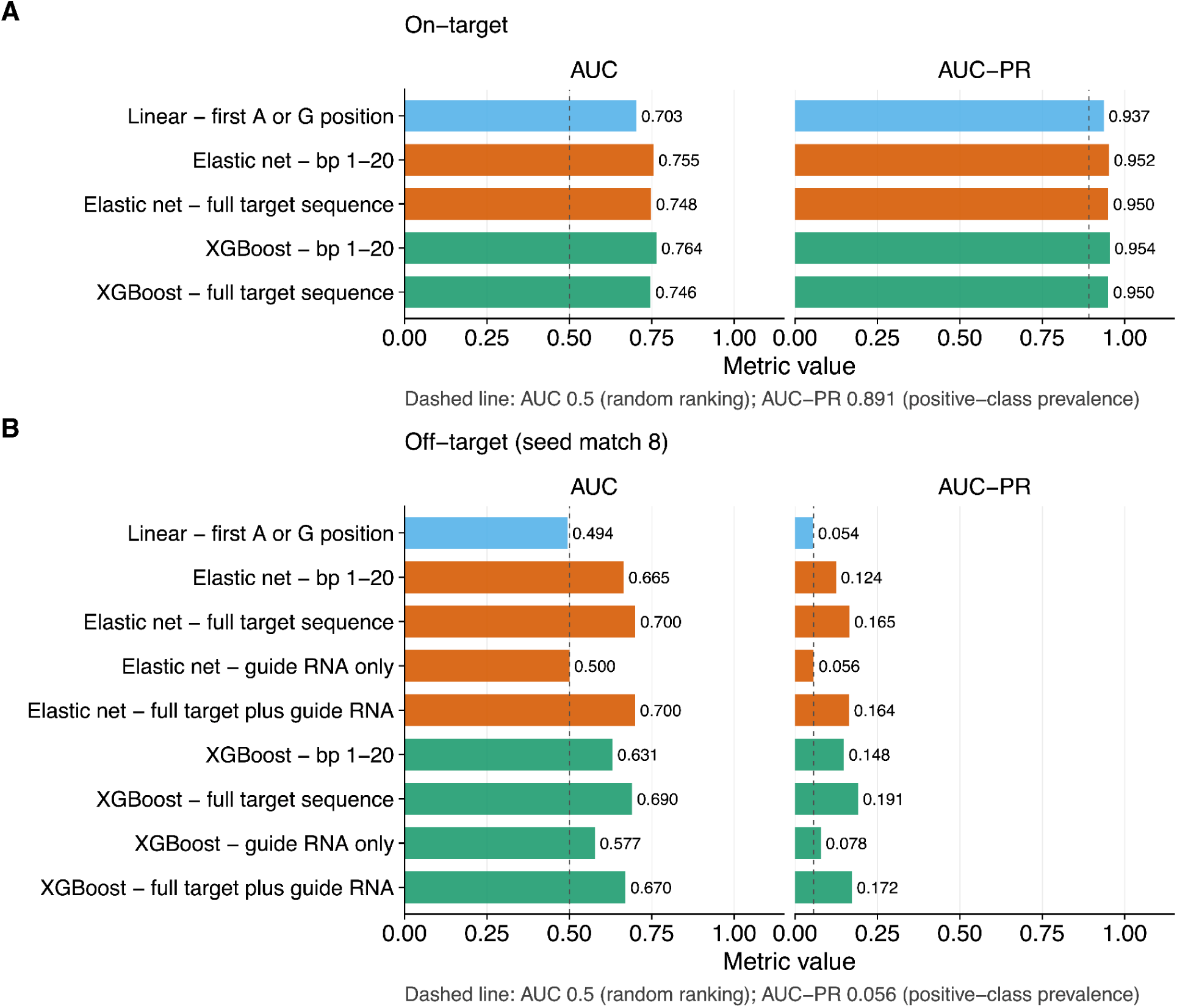
Performance comparison of computational models for predicting target activity. Area under the ROC curve (AUC) and area under the precision-recall curve (AUC-PR) across linear, elastic net, and XGBoost models incorporating varying sequence feature sets for (A) on-target efficacy and (B) off-target repression.

**Figure S6.**
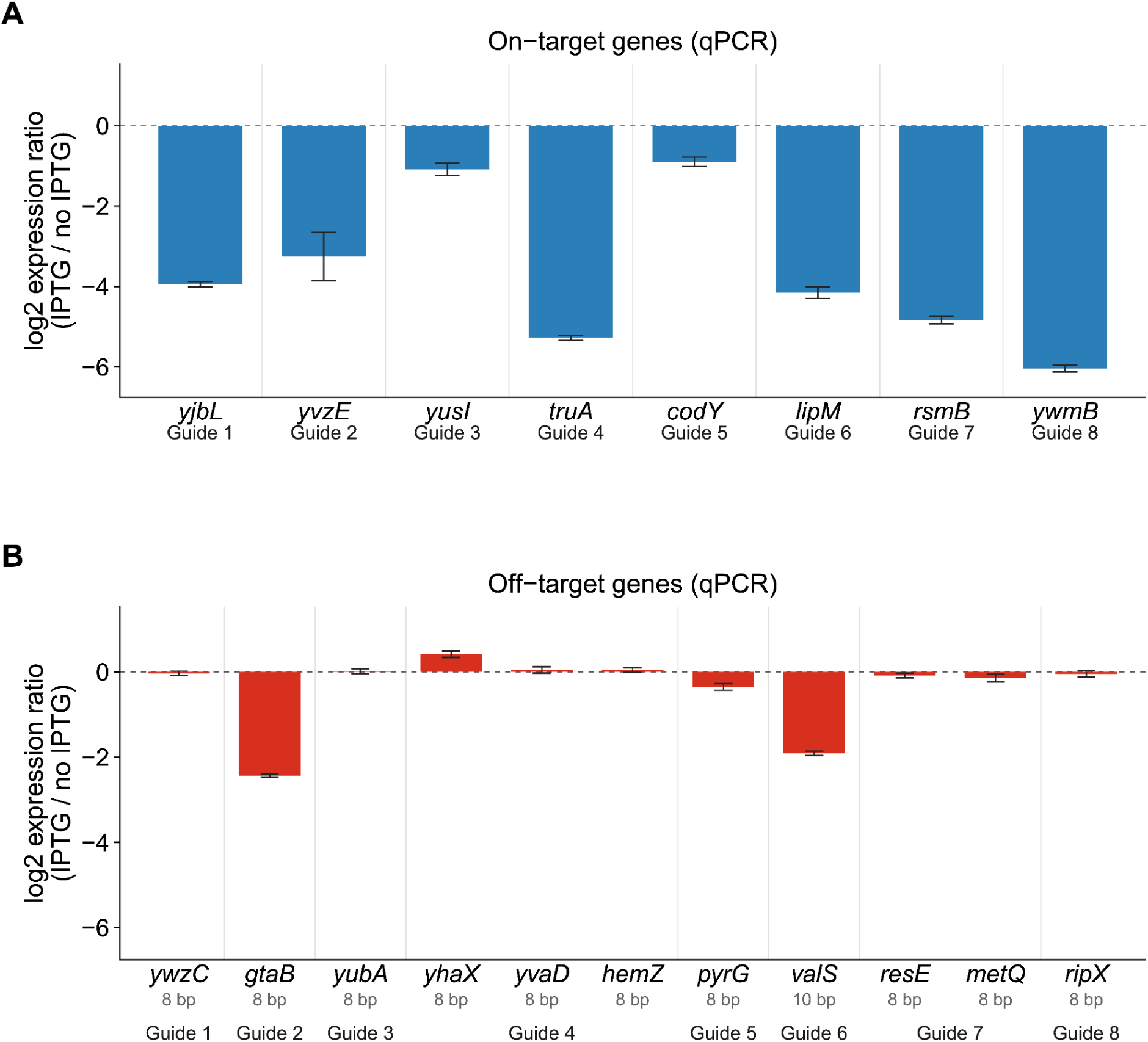
RT-qPCR endogenous genome validation. Validation rates of screen-identified on-target (A) and off-target (B) repression at endogenous genomic loci measured by RT-qPCR, demonstrating robust on-target concordance and highlighting the challenge of predicting endogenous off-target activity from linear sequence context alone. Error bars are 95% bootstrap percentile confidence intervals on the group mean.

## References

1. Shalem, O., Sanjana, N.E., Hartenian, E., Shi, X., Scott, D.A., Mikkelson, T., Heckl, D., Ebert, B.L., Root, D.E., Doench, J.G., et al. (2014). Genome-scale CRISPR-Cas9 knockout screening in human cells. Science 343, 84–87.

2. Gilbert, L.A., Horlbeck, M.A., Adamson, B., Villalta, J.E., Chen, Y., Whitehead, E.H., Guimaraes, C., Panning, B., Ploegh, H.L., Bassik, M.C., et al. (2014). Genome-Scale CRISPR-Mediated Control of Gene Repression and Activation. Cell 159, 647–661.

3. Jinek, M., Chylinski, K., Fonfara, I., Hauer, M., Doudna, J.A., and Charpentier, E. (2012). A programmable dual-RNA-guided DNA endonuclease in adaptive bacterial immunity. Science 337, 816–821.

4. Qi, L.S., Larson, M.H., Gilbert, L.A., Doudna, J.A., Weissman, J.S., Arkin, A.P., and Lim, W.A. (2013). Repurposing CRISPR as an RNA-guided platform for sequence-specific control of gene expression. Cell 152, 1173–1183.

5. Bikard, D., Jiang, W., Samai, P., Hochschild, A., Zhang, F., and Marraffini, L.A. (2013). Programmable repression and activation of bacterial gene expression using an engineered CRISPR-Cas system. Nucleic Acids Res 41, 7429–7437.

6. Peters, J.M., Colavin, A., Shi, H., Czarny, T.L., Larson, M.H., Wong, S., Hawkins, J.S., Lu, C.H.S., Koo, B.-M., Marta, E., et al. (2016). A Comprehensive, CRISPR-based Functional Analysis of Essential Genes in Bacteria. Cell 165, 1493–1506.

7. Horlbeck, M.A., Gilbert, L.A., Villalta, J.E., Adamson, B., Pak, R.A., Chen, Y., Fields, A.P., Park, C.Y., Corn, J.E., Kampmann, M., et al. (2016). Compact and highly active next-generation libraries for CRISPR-mediated gene repression and activation. Elife 5. 10.7554/eLife.19760.

8. de Bakker, V., Liu, X., Bravo, A.M., and Veening, J.-W. (2022). CRISPRi-seq for genome-wide fitness quantification in bacteria. Nat Protoc 17, 252–281.

9. Calvo-Villamañán, A., Ng, J.W., Planel, R., Ménager, H., Chen, A., Cui, L., and Bikard, D. (2020). On-target activity predictions enable improved CRISPR-dCas9 screens in bacteria. Nucleic Acids Res 48, e64.

10. Cui, L., Vigouroux, A., Rousset, F., Varet, H., Khanna, V., and Bikard, D. (2018). A CRISPRi screen in E. coli reveals sequence-specific toxicity of dCas9. Nat Commun 9, 1912.

11. Doench, J.G., Fusi, N., Sullender, M., Hegde, M., Vaimberg, E.W., Donovan, K.F., Smith, I., Tothova, Z., Wilen, C., Orchard, R., et al. (2016). Optimized sgRNA design to maximize activity and minimize off-target effects of CRISPR-Cas9. Nat Biotechnol 34, 184–191.

12. Hsu, P.D., Scott, D.A., Weinstein, J.A., Ran, F.A., Konermann, S., Agarwala, V., Li, Y., Fine, E.J., Wu, X., Shalem, O., et al. (2013). DNA targeting specificity of RNA-guided Cas9 nucleases. Nat Biotechnol 31, 827–832.

13. Replogle, J.M., Saunders, R.A., Pogson, A.N., Hussmann, J.A., Lenail, A., Guna, A., Mascibroda, L., Wagner, E.J., Adelman, K., Lithwick-Yanai, G., et al. (2022). Mapping information-rich genotype-phenotype landscapes with genome-scale Perturb-seq. Cell 185, 2559–2575.e28.

14. Zhu, R., Dann, E., Yan, J., Reyes Retana, J., Goto, R., Guitche, R.C., Brixi, L., Ota, M., Hartman, A., Roth, T.L., et al. (2026). Genome-scale perturb-seq in primary human CD4 T cells maps context-specific regulators of T cell programs and human immune traits. Cell 189, 6988–7012.e17.

15. Liu, X., Kimmey, J.M., Matarazzo, L., de Bakker, V., Van Maele, L., Sirard, J.-C., Nizet, V., and Veening, J.-W. (2021). Exploration of Bacterial Bottlenecks and Streptococcus pneumoniae Pathogenesis by CRISPRi-Seq. Cell Host Microbe 29, 107–120.e6.

16. Jost, M., Santos, D.A., Saunders, R.A., Horlbeck, M.A., Hawkins, J.S., Scaria, S.M., Norman, T.M., Hussmann, J.A., Liem, C.R., Gross, C.A., et al. (2020). Titrating gene expression using libraries of systematically attenuated CRISPR guide RNAs. Nat Biotechnol 38, 355–364.

17. van Gestel, J., Hawkins, J.S., Todor, H., and Gross, C.A. (2021). Computational pipeline for designing guide RNAs for mismatch-CRISPRi. STAR Protoc 2, 100521.

18. Srikanth, S., Zheng, F., Drepanos, L.M., Shah, S.T., Kaplan, E.G., Gibson, D., Lynch, G.O., Uebele, A.T., Reint, G., Merzouk, S., et al. (2026). Optimized parameters for CRISPR-Cas9 interference library design. Cell Genom 6, 101338.

19. Rohatgi, N., Fortin, J.-P., Lau, T., Ying, Y., Zhang, Y., Lee, B.L., Costa, M.R., and Reja, R. (2024). Seed sequences mediate off-target activity in the CRISPR-interference system. Cell Genom 4, 100693.

20. Tycko, J., Wainberg, M., Marinov, G.K., Ursu, O., Hess, G.T., Ego, B.K., Aradhana, Li, A., Truong, A., Trevino, A.E., et al. (2019). Mitigation of off-target toxicity in CRISPR-Cas9 screens for essential non-coding elements. Nature Communications 10, 4063.

21. Rostain, W., Grebert, T., Vyhovskyi, D., Pizarro, P.T., Tshinsele-Van Bellingen, G., Cui, L., and Bikard, D. (2023). Cas9 off-target binding to the promoter of bacterial genes leads to silencing and toxicity. Nucleic Acids Res 51, 3485–3496.

22. Hartman, A., Blair, J., Nguyen, T., Dyson, K., Bradu, A., Takacsi-Nagy, O., Santostefano, K., Boade, T., Bolaños, M., Zhu, R., et al. (2026). Systematic identification of seed-driven off-target effects in Perturb-seq experiments. bioRxiv. 10.64898/2026.03.27.714658.

23. Sánchez-Rivera, F.J., Diaz, B.J., Kastenhuber, E.R., Schmidt, H., Katti, A., Kennedy, M., Tem, V., Ho, Y.-J., Leibold, J., Paffenholz, S.V., et al. (2022). Base editing sensor libraries for high-throughput engineering and functional analysis of cancer-associated single nucleotide variants. Nat Biotechnol 40, 862–873.

24. Gould, S.I., Wuest, A.N., Dong, K., Johnson, G.A., Hsu, A., Narendra, V.K., Atwa, O., Levine, S.S., Liu, D.R., and Sánchez Rivera, F.J. (2024). High-throughput evaluation of genetic variants with prime editing sensor libraries. Nature Biotechnology 43, 1648–1662.

25. Cirincione, A., Simpson, D., Yan, W., McNulty, R., Ravisankar, P., Solley, S.C., Yan, J., Lim, F., Farley, E.K., Singh, M., et al. (2024). A benchmarked, high-efficiency prime editing platform for multiplexed dropout screening. Nature Methods 22, 92–101.

26. Tianqi Chen, C.G. (2016). XGBoost: A Scalable Tree Boosting System. In Proceedings of the 22nd ACM SIGKDD International Conference on Knowledge Discovery and Data Mining (ACM), pp. 785–794.

27. Adamson, B., Norman, T.M., Jost, M., and Weissman, J.S. (2018). Approaches to maximize sgRNA-barcode coupling in Perturb-seq screens. bioRxiv. 10.1101/298349.

28. Feldman, D., Singh, A., Garrity, A.J., and Blainey, P.C. (2018). Lentiviral co-packaging mitigates the effects of intermolecular recombination and multiple integrations in pooled genetic screens. bioRxiv. 10.1101/262121.

29. Feldman, D., Singh, A., Schmid-Burgk, J.L., Carlson, R.J., Mezger, A., Garrity, A.J., Zhang, F., and Blainey, P.C. (2019). Optical Pooled Screens in Human Cells. Cell 179, 787–799.e17.

30. Plumlee, C.R., Duffy, F.J., Gern, B.H., Delahaye, J.L., Cohen, S.B., Stoltzfus, C.R., Rustad, T.R., Hansen, S.G., Axthelm, M.K., Picker, L.J., et al. (2021). Ultra-low Dose Aerosol Infection of Mice with Mycobacterium tuberculosis More Closely Models Human Tuberculosis. Cell Host Microbe 29, 68–82.e5.

31. Plumlee, C.R., Barrett, H.W., Shao, D.E., Lien, K.A., Cross, L.M., Cohen, S.B., Edlefsen, P.T., and Urdahl, K.B. (2023). Assessing vaccine-mediated protection in an ultra-low dose Mycobacterium tuberculosis murine model. PLOS Pathogens 19, e1011825.

32. Ringel, T., Frey, N., Ringnalda, F., Janjuha, S., Cherkaoui, S., Butz, S., Srivatsa, S., Pirkl, M., Russo, G., Villiger, L., et al. (2020). Genome-Scale CRISPR Screening in Human Intestinal Organoids Identifies Drivers of TGF-β Resistance. Cell Stem Cell 26, 431–440.e8.

33. Esk, C., Lindenhofer, D., Haendeler, S., Wester, R.A., Pflug, F., Schroeder, B., Bagley, J.A., Elling, U., Zuber, J., von Haeseler, A., et al. (2020). A human tissue screen identifies a regulator of ER secretion as a brain-size determinant. Science 370, 935–941.

34. Peters, J.M., Koo, B.-M., Patino, R., Heussler, G.E., Hearne, C.C., Qu, J., Inclan, Y.F., Hawkins, J.S., Lu, C.H.S., Silvis, M.R., et al. (2019). Enabling genetic analysis of diverse bacteria with Mobile-CRISPRi. Nat Microbiol 4, 244–250.

35. Riley, L.A., and Guss, A.M. (2021). Approaches to genetic tool development for rapid domestication of non-model microorganisms. Biotechnol Biofuels 14, 30.

36. Koo, B.-M., Kritikos, G., Farelli, J.D., Todor, H., Tong, K., Kimsey, H., Wapinski, I., Galardini, M., Cabal, A., Peters, J.M., et al. (2017). Construction and Analysis of Two Genome-Scale Deletion Libraries for Bacillus subtilis. Cell Syst 4, 291–305.e7.

37. Lalanne, J.-B., Taggart, J.C., Guo, M.S., Herzel, L., Schieler, A., and Li, G.-W. (2018). Evolutionary Convergence of Pathway-Specific Enzyme Expression Stoichiometry. Cell 173, 749–761.e38.

38. Hawkins, J.S., Silvis, M.R., Koo, B.-M., Peters, J.M., Osadnik, H., Jost, M., Hearne, C.C., Weissman, J.S., Todor, H., and Gross, C.A. (2020). Mismatch-CRISPRi Reveals the Co-varying Expression-Fitness Relationships of Essential Genes in Escherichia coli and Bacillus subtilis. Cell Syst 11, 523–535.e9.

39. Stortchevoi, A., Kamelamela, N., and Levine, S.S. (2020). SPRI beads-based size selection in the range of 2-10kb. J. Biomol. Tech. 31, 7–10.

40. Langmead, B., and Salzberg, S.L. (2012). Fast gapped-read alignment with Bowtie 2. Nat Methods 9, 357–359.

41. Love, M.I., Huber, W., and Anders, S. (2014). Moderated estimation of fold change and dispersion for RNA-seq data with DESeq2. Genome Biol. 15, 550.

42. Langmead, B., Trapnell, C., Pop, M., and Salzberg, S.L. (2009). Ultrafast and memory-efficient alignment of short DNA sequences to the human genome. Genome Biol. 10, R25.

43. Robinson, M.D., McCarthy, D.J., and Smyth, G.K. (2010). edgeR: a Bioconductor package for differential expression analysis of digital gene expression data. Bioinformatics 26, 139–140.

